# CaliciTyper: a command-line tool for dual genotyping and genomic surveillance of noroviruses and sapoviruses

**DOI:** 10.64898/2026.12.16.774617

**Authors:** Amy H. Fitzpatrick, Agnieszka Rupnik, Fiona Crispie, Sinéad Keaveney, Paul D. Cotter

## Abstract

*Norovirus* causes approximately 18% of acute gastroenteritis worldwide, while sapovirus causes 4-7% of cases, particularly in young children. Both viruses evolve rapidly due to an error-prone polymerase and frequent recombination between the polymerase and capsid genes. Emerging variants evade temporal population immunity, necessitating dual typing of both regions during surveillance and outbreaks. Many laboratories rely on web portals or pipelines restricted to norovirus, limiting throughput and reproducibility in routine surveillance. Therefore, there is a need for software to type both genera reproducibly at scale.

Here we present CaliciTyper, the first open-source containerised command-line tool for dual typing of norovirus and sapovirus under current nomenclature. Separate analysis modules assign norovirus immunotypes, screen for novel genotypes or recombination and optionally annotate antigenic sites strictly on norovirus GII.4 capsids. Performance was evaluated on 5,986 GenBank *Caliciviridae* sequences (5,658 non-reference), held-out reference viruses, *in-silico* or simulated amplicons and independent panels of post-2024 genomes and full-length recombination controls.

Concordance with NoroNet was 99.5% for norovirus capsid, 99.8% for norovirus polymerase and 95.7% for sapovirus capsid. Leave-one-out analysis recovered 99.3% of human norovirus and 94.7% of dual-region sapovirus references with zero misassignments, and synthetic consensus perturbations yielded zero misassignments across 3,283 evaluations. Sapovirus polymerase yield was lower (44.9%), reflecting capsid-only GenBank entries and incomplete reference coverage. All post-2024 genomes received the correct genotype; with divergent norovirus GII.4 variants withheld or flagged. In total, 38 of 44 amplified assays reached 98.8–100.0% precision and simulated capsid amplicons reached 99.9% precision. Recombination screening achieved 87.5% sensitivity and 77.8% specificity on the full-length controls.

The full set of 5,986 sequences were typed in 20.8 minutes using 426 megabytes of memory. Overall, CaliciTyper provides a reliable and reproducible offline workflow for routine dual typing, and its recombination screening offers a tractable entry point for phylogenetic confirmation of candidate events.

**Impact statement:** Reproducible dual genotyping of norovirus and sapovirus is essential for clinical and environmental surveillance of viral gastroenteritis. Many laboratories currently rely on web servers that lack fixed reference database versions or can become unavailable during service outages, or on pipelines limited to norovirus. CaliciTyper is an offline containerised tool that combines validated dual genotyping of norovirus under current nomenclature with sapovirus capsid typing and provisional sapovirus polymerase typing under the 2024 scheme with modest memory requirements. Separate analysis modules quantify uncertainty in sapovirus distances, assign human norovirus immunotypes, screen genomes for novel genotypes and recombination and optionally annotate antigenic sites on norovirus GII.4 capsid sequences. Uncertain calls are withheld and a missing-reference warning flags divergent variants of norovirus GII.4 to reduce silent mislabelling. Amplicon benchmarks also define practical fragment-length limits for routine genotyping and real-time diagnostic assays.

**Data summary:** All supporting data, code and scripts used in this study are available in the article, Supplementary Information or public repositories listed below. No new sequencing data were generated.

*Software and environments:* Source code (MIT licence), Conda files (environment.yml, environment.lock.yml) and Apptainer definitions (containers/calicityper-tools.def, containers/calicityper.def; container digest sha256:f09848454f9a343e994358910b069af2f4f36c72cf602d9b05af1bb894e326ac) are hosted at https://github.com/ahfitzpa/CaliciTyper (release v0.8.2: https://github.com/ahfitzpa/CaliciTyper/releases/tag/v0.8.2; archived release: doi:10.5281/zenodo.25294018; concept doi:10.5281/zenodo.25007210; v0.8.2 is a packaging and documentation sync over the benchmarked v0.8.1 codebase with unchanged algorithms).

*Reference dataset (v0.8.1) and synthetic controls:* Analyses used reference dataset v0.8.1 (662 records across 509 versioned and 476 unique base GenBank accessions in 229 files; SHA-256 e5e7f55b803832332177a9e8d90f64606c614c2bd319d368f70efee4ec2d1475, checked with calicityper setup --verify-only). This dataset is distributed as GitHub release asset reference-0.8.1 and archived with nine synthetic recombination alignments at doi:10.5281/zenodo.24354774 (concept doi:10.5281/zenodo.24161235).

*Benchmarking code and tables:* Scripts for the validation benchmarks and figures are available at https://github.com/ahfitzpa/CaliciTyper_manuscript, with scored benchmark tables archived at doi:10.5281/zenodo.25292515 (concept doi:10.5281/zenodo.25292514). Commands for reproducing the primary analyses are detailed in Supplementary Methods S3.

*External datasets:* The 5,986-sequence *Caliciviridae* GenBank panel (February 2024) with RIVM baseline typing was downloaded from https://github.com/zhuzhanji/NorovirusGenotyping (commit b02c2b4) [1,2]. Simulated Region C capsid amplicons were taken from our previous benchmark (doi:10.5281/zenodo.7271067) [3,4]. Reference taxonomies follow Chhabra et al. [5] and Zhao et al. [6], with norovirus immunotypes and GII.4 epitopes from Parra et al. [7,8] and Kendra et al. [9].

## Introduction

Members of the family *Caliciviridae* are non-enveloped, positive-sense RNA viruses of ∼6.4–8.5 kb spanning 11 genera that differ by >60% in the complete amino-acid sequence of the major capsid protein (VP1) [10,11]. Among these genera, norovirus in the genus *Norovirus* and sapovirus in the genus *Sapovirus* are often implicated in outbreaks of acute human gastroenteritis worldwide [12– 14]. Both viruses replicate via an RNA-dependent RNA polymerase, known as RdRp or mature non-structural protein NS7, which lacks proofreading activity. Mutations therefore accumulate rapidly in VP1 and permit new variants to evade temporal population immunity.

In addition, during co-infection, template switching results in recombination and can lead to chimeric viruses with potential for altered transmission or epidemic spread [15,16]. Co-infection is especially pertinent in outbreaks of foodborne illness and challenging matrices such as wastewater and filter-feeding shellfish that harbour multiple circulating viruses. Breakpoints are typically observed at the junction of RdRp and VP1 (Fig. 1(a)). This separates the evolutionary histories of the polymerase and capsid genes and permits a single capsid genotype to associate with multiple polymerases over time. Therefore, dual typing of both regions of the genome is required for outbreak investigations and routine surveillance [5,6,17–19]. The RdRp region is used to determine the polymerase type (P-type) and P-group, such as norovirus GII.P16 or sapovirus GI.P1, while the VP1 region is used to determine the capsid genotype and genogroup, such as norovirus GII.4 or sapovirus GI.1. Both types are reported in Capsid[P-type] format, such as norovirus GII.4_Sydney[P16] or sapovirus GI.1[P1].

**Fig. 1.**
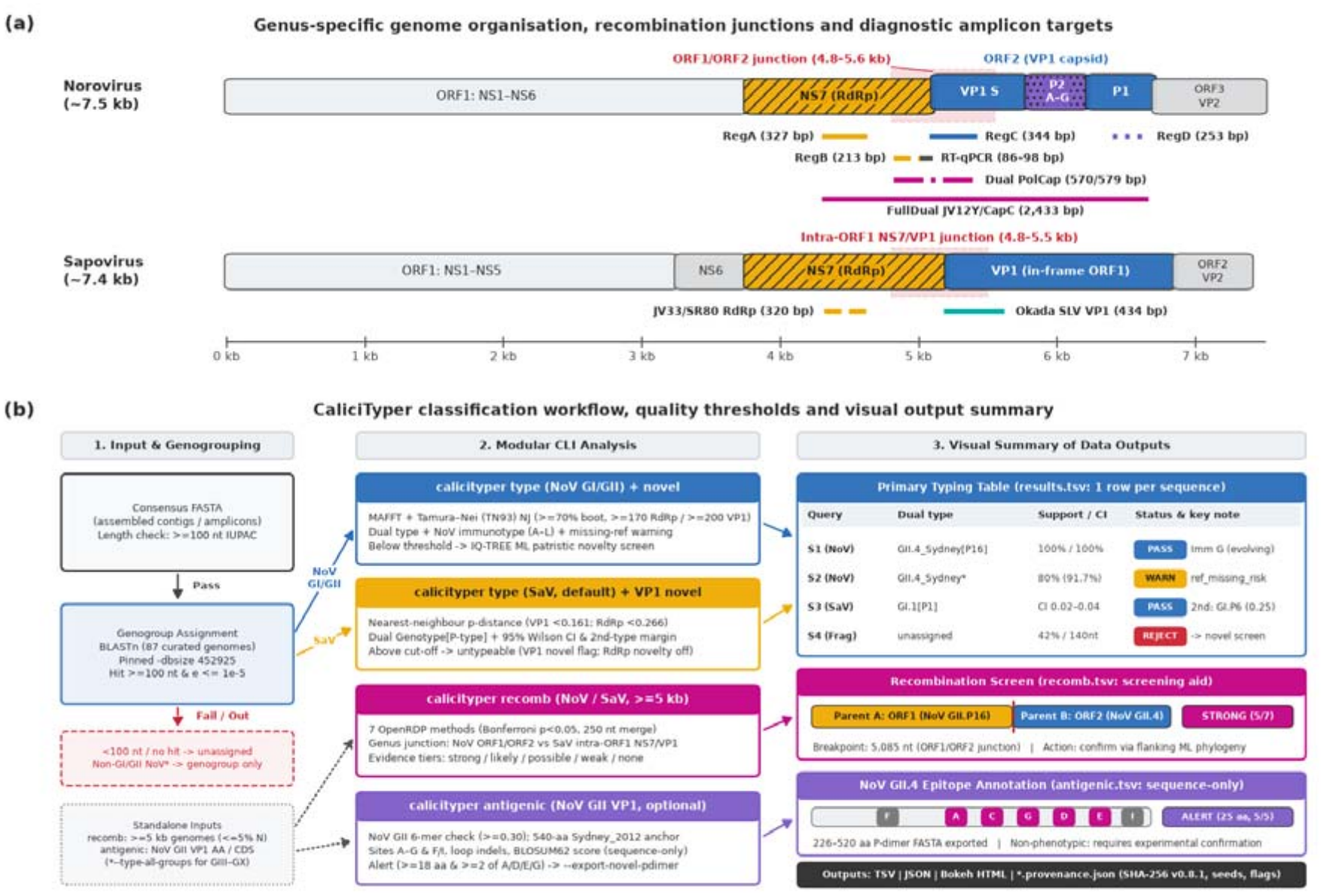
CaliciTyper combines norovirus and sapovirus dual typing, novelty screening, recombination screening and antigenic-site annotation in an offline workflow. (a) Comparison of norovirus (∼7.5 kb; ORF1 encoding RdRp/NS7, ORF2 encoding VP1 capsid S–P1–P2 with GII.4 antigenic sites A–G, ORF3 encoding VP2 and the ORF1/ORF2 recombination junction) and sapovirus (∼7.4 kb; single continuous ORF1 polyprotein encoding NS1–NS6, NS7/RdRp and VP1 with the intra-ORF1 NS7/VP1 recombination junction, plus ORF2 encoding VP2), overlaid with representative surveillance genotyping amplicons and 86–98 bp RT-qPCR screening targets evaluated *in-silico*. (b) Three-column CaliciTyper workflow linking consensus FASTA input and BLASTn genogrouping (left) through the four analysis modules (type/novel for norovirus GI/GII using Tamura–Nei [TN93] neighbour-joining and sapovirus, recomb and optional antigenic; middle) to a visual summary of outputs (right): primary typing table (results.tsv) showing accepted dual calls, missing-reference warnings (variant_reference_missing_risk), sapovirus uncertainty confidence intervals and rejected candidates; recombination breakpoint event card (recomb.tsv, screening aid); sequence-only norovirus GII.4 antigenic-site map (antigenic.tsv); and companion run-summary files recording the fixed analysis settings and reference dataset version used.

In terms of genome organisation, norovirus and sapovirus also differ markedly (Fig. 1(a)). In norovirus, RdRp lies at the 3′ end of ORF1, with VP1 in ORF2 and VP2 in ORF3, separated by the ORF1/ORF2 junction located ∼4.8–5.6 kb from the 5′ end where recombination typically occurs [5]. In contrast, sapovirus encodes all non-structural proteins (NS1–NS6 and NS7/RdRp) together with VP1 as a single continuous ORF1 polyprotein containing an internal NS7/VP1 junction located ∼4.8– 5.5 kb from the 5′ end, followed by VP2 in ORF2 [6,19]. Based on this organisation, typing of sapovirus has been updated from earlier capsid-only schemes [20–22] to a dual system [6]. In the case of human norovirus GI and GII genotypes, phylogeny of VP1 has also been mapped onto cross-protective immunotypes A–L and evolutionary patterns (static or evolving), alongside defined antigenic sites of norovirus GII.4 [7–9].

Routine typing of caliciviruses has been primarily conducted via web portals, including the RIVM NoroNet Typing Tool [23,24], Genome Detective [25] and the US CDC Human Calicivirus Typing (HuCaT) tool [26]. These portals are convenient for occasional clinical use, but browser-based tools hinder integration into automated pipelines for high-throughput sequencing (HTS), limit batch processing, prevent offline execution and rarely expose fixed versions of reference databases [6,27]. Hosted portals are also vulnerable to service interruptions. Notably, the CDC HuCaT web portal (calicivirustypingtool.cdc.gov) was disabled and unavailable at the time of evaluation in December 2026. This prevented a live comparison of the two tools and demonstrated the operational risk of relying solely on external web services. General classification tools for metagenomics such as MMseqs2, Kraken 2, Kaiju, Centrifuge and CLARK only classify to species level [28–32]. NCBI VADR [33] checks GenBank submissions for quality of sequences but does not assign dual genotypes. Other workflows built on Nextflow (nf-core [34], noro-typing-nf [35]), Snakemake [36] or standalone command-line interface (CLI) tools such as NorotyperII [37], MGtree [38] and Nextstrain/Nextclade [39,40] are limited to analysis of raw reads or typing of norovirus only (Table 1). A standardised offline CLI tool for both genera is therefore required.

**Table 1.**
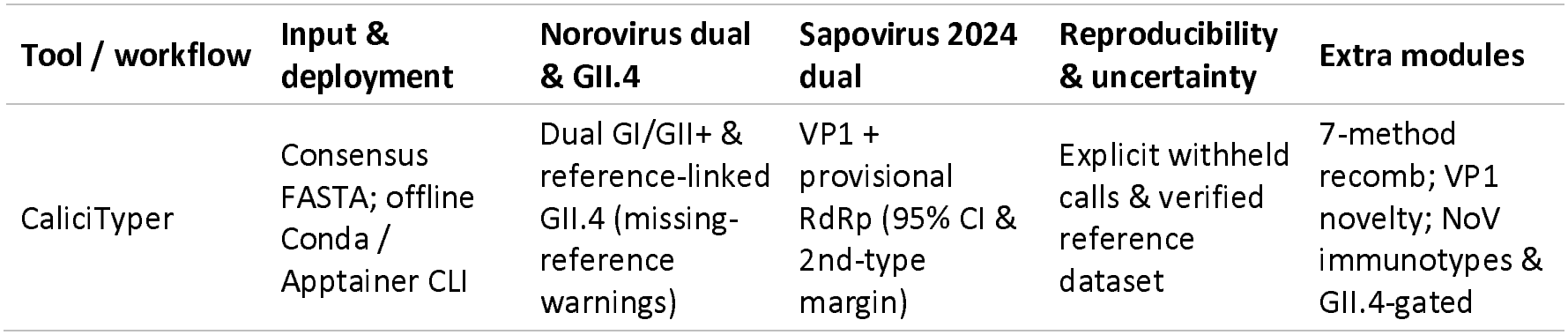
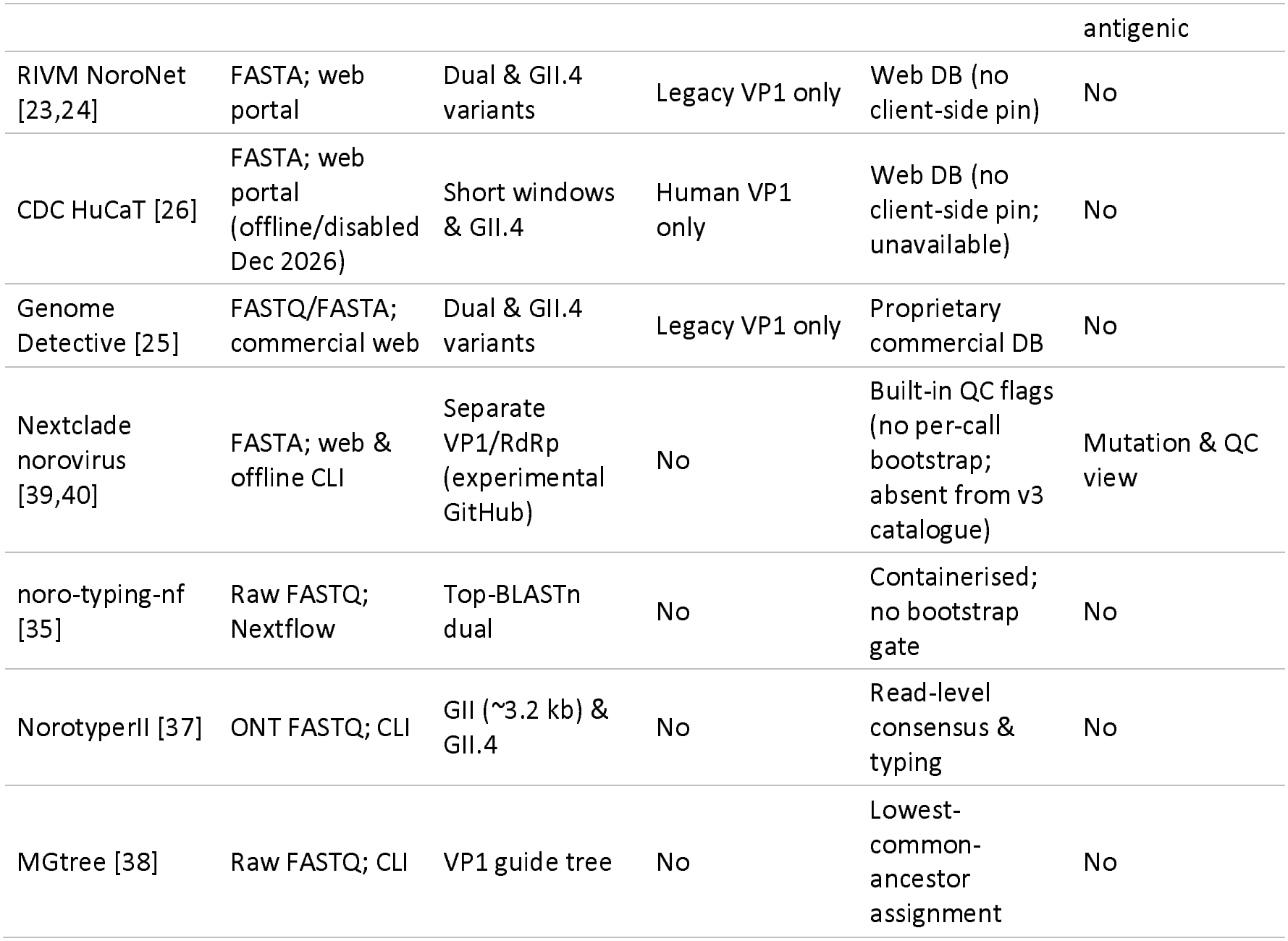
Comparison of capabilities and deployment features between CaliciTyper and existing web-based or command-line calicivirus genotyping tools.

| **Tool / workflow** | **Input & deployment** | **Norovirus dual & GII.4** | **Sapovirus 2024 dual** | **Reproducibility & uncertainty** | **Extra modules** |
|---|---|---|---|---|---|
| CaliciTyper | Consensus FASTA; offline Conda / Apptainer CLI | Dual GI/GII+ & reference-linked GII.4 (missing-reference warnings) | VP1 + provisional RdRp (95% CI & 2nd-type margin) | Explicit withheld calls & verified reference dataset | 7-method recomb; VP1 novelty; NoV immunotypes & GII.4-gated antigenic |
| RIVM NoroNet [23,24] | FASTA; web portal | Dual & GII.4 variants | Legacy VP1 only | Web DB (no client-side pin) | No |
| CDC HuCaT [26] | FASTA; web portal (offline/disabled Dec 2026) | Short windows & GII.4 | Human VP1 only | Web DB (no client-side pin; unavailable) | No |
| Genome Detective [25] | FASTQ/FASTA; commercial web | Dual & GII.4 variants | Legacy VP1 only | Proprietary commercial DB | No |
| Nextclade norovirus [39,40] | FASTA; web & offline CLI | Separate VP1/RdRp (experimental GitHub) | No | Built-in QC flags (no per-call bootstrap; absent from v3 catalogue) | Mutation & QC view |
| noro-typing-nf [35] | Raw FASTQ; Nextflow | Top-BLASTn dual | No | Containerised; no bootstrap gate | No |
| NorotyperII [37] | ONT FASTQ; CLI | GII (~3.2 kb) & GII.4 | No | Read-level consensus & typing | No |
| MGtree [38] | Raw FASTQ; CLI | VP1 guide tree | No | Lowest-common-ancestor assignment | No |

To address this gap, this work presents CaliciTyper, an offline CLI tool to type consensus sequences of norovirus and sapovirus according to current dual nomenclature [5,6,17] and the phylogenetic typing method of the RIVM NoroNet portal [23]. Typing accuracy was compared to current reference schemes and the practical limits of fragment length were established for routine genotyping and diagnostic assays. Performance was also evaluated on post-2024 variants, noisy consensus perturbations and independent recombination controls to determine where fixed reference virus sets remain appropriate and where updates are needed.

## Methods

### Software implementation and deployment

CaliciTyper was written in Python ≥3.10 (v3.12.16 in the locked environment) using NumPy v2.5.5 [41], Biopython v1.88 [42], pandas v3.1.1 [43], optional Numba v0.68.1 [44] and optional Bokeh v3.10.0. BLAST+ v2.17.0 [45] and MAFFT v7.526 [46] were used as external tools. IQ-TREE v3.1.4 [47] was used to screen for novel genotypes and OpenRDP v0.1.0 (commit b42d9e5) [48] was used to screen for recombination. OpenRDP requires a separate numpy<2 Python environment isolated from the numpy>=2 runtime of CaliciTyper inside the Apptainer image. Recombination screening required ∼20–50 min of CPU time per alignment of nine genomes. The code was verified with 193 automated tests (180 default, 13 extended). A versioned reference dataset (v0.8.1) was used across all four analysis modules. This dataset was installed and checked with calicityper setup so that files of the reference dataset were identical across laboratories (Fig. 1, Table 2 and Table S0). Software was installed reproducibly via Conda (environment.yml, environment.lock.yml) and Apptainer containers (containers/calicityper-tools.def, containers/calicityper.def). Fixed settings of each run, namely version of software, parameters, random seeds and version of the reference dataset, were saved in <out>.provenance.json. Where private or newly published reference variants are added to a local copy of the database, the manifest of files is rebuilt with calicityper setup --rebuild-manifest --data-dir <dir> (Supplementary Methods S3). Limits of memory, checks across rebuilt Linux environments and commands to run each benchmark are detailed in Supplementary Methods S3. Benchmarks were run on the UCD ‘Sonic’ HPC cluster using Intel Xeon Gold 6542Y nodes and SLURM [49]. Figures were plotted in Matplotlib v3.11.2 [50] using the ggsci BMJ palette [51].

**Table 2.** Overview of CaliciTyper analysis modules, detailing their target viruses, classification thresholds, output files and benchmarked runtime performance.

| **Module** | **Scope** | **Core method & quality thresholds** | **Outputs** | **Measured performance** |
|---|---|---|---|---|
| type (norovirus) | Norovirus GI/GII validated (other human GIV/GVIII/GIX & animal GIII/GV–GVII/GX optional via --type-all-groups) | BLASTn genogrouping (≥100 unambiguous ACGTU nt), MAFFT --addfragments --6merpair --keeplength alignment and Tamura–Nei (TN93) neighbour-joining tree (closest 2 refs/type by overlap p-distance, 0 = unlimited; 100 bootstraps; accept ≥70% support and minimum alignment lengths of 170 nt RdRp / 200 nt VP1); missing-reference warning for divergent GII.4 (variant_reference_missing_risk, <70% variant support or <94% identity); human GI/GII immunotypes (A–L) and evolutionary patterns (static vs evolving) | TSV, JSON, HTML, .provenance.json | N = 1: 2.36 s (163 MB RAM); N = 100 (8t): 23.5 s (127 MB); N = 5,986 (16t, combined with novel): 20.8 min (426 MB) |
| type (sapovirus) | Multi-genogroup sapovirus (on by default; RdRp P-types provisional) | Nearest-neighbour p-distance (VP1 <0.161/0.503; RdRp <0.266/0.531) with 95% Wilson CI & 2nd-type margin; ≥cut-off returns untypeable; ≥100 aligned / ≥50 comparable bases; excluded from norovirus immunotypes | Same TSV/JSON (dual_type, distance_ci, second_type, distance_margin) | Included in type runs above |
| novel | Norovirus VP1/RdRp + sapovirus VP1 | Norovirus: IQ-TREE ML patristic mean + 2 × SD (runtime fallback to NJ patristic with warning if IQ-TREE absent); sapovirus VP1: cut-off (0.161 < p ≤ 0.503); sapovirus RdRp unscreened (not_assessable) | TSV + run summary | Runs combined with type or standalone |
| recomb | Norovirus & sapovirus (screening aid; separate numpy<2 OpenRDP env) | 7 OpenRDP methods (Bonferroni p < 0.05, 250 nt merge) + bootstrapped flanking nearest-neighbour TN93 segment support; evidence tiers (strong: ≥3 methods + distinct parents [normalised min(1.0, TN93/0.10) >= 0.5, i.e. TN93 >= 0.05]; likely: ≥3; possible: 2); automatic parental_role_warning when query appears primarily as a parent | Event TSV/JSON + run summary | Alignment-dependent (~20–50 min per 7.2 kb × 9 alignment) |
| antigenic | Norovirus GII.4 VP1 (sequence annotation) | Norovirus GII.4 short peptide-motif guard (≥0.30 to a GII.4 VP1 reference; non-GII.4 refused unless --skip-input-check) and 540-aa GII.4 anchor (default Sydney_2012 JX459908.1; custom post-2024 GII.4 --anchor/--reference supported); Sites A–G, F, I, loop indels, BLOSUM62 site_radicality, 8 coevolving pairs, sequence_antigenic_alert, protruding (P)-domain dimer export (--export-novel-pdimer, 226–520 aa) | TSV, optional P-domain dimer FASTA, .provenance.json | <1 s pre-aligned; --unaligned invokes MAFFT |

Alt-text: Two-panel programmatic figure: (a) norovirus and sapovirus genome maps showing polymerase–capsid recombination junctions, genotyping amplicons and RT-qPCR targets; (b) three-column CaliciTyper workflow diagram connecting input genogrouping and four analysis modules to visual previews of the typing table, recombination event card, norovirus GII.4 antigenic-site map and output format summary.

### Genotyping, novelty screening, recombination detection and GII.4 epitope annotation

In CaliciTyper type, sequences shorter than 100 unambiguous bases (strictly A/C/G/T/U, excluding gaps, lowercase n and IUPAC ambiguity codes) were rejected prior to genogrouping. Genogroups were assigned with BLASTn using an alignment of ≥100 nt and an e-value of ≤1e-5 against 87 curated whole genomes of reference viruses (48 norovirus or other *Caliciviridae* and 39 sapovirus). Sequences of human norovirus GI and GII were aligned onto 228 RdRp and 166 VP1 pre-aligned reference viruses [5] using MAFFT with --addfragments --6merpair --keeplength. This mode of alignment keeps coordinates of the reference alignment fixed across batch queries by omitting query-specific insertions prior to calculation of distances. Neighbour-joining trees were built from Tamura–Nei (TN93) distances [52,53] with 100 replicates of the bootstrap [54]. This followed the established framework of PAUP* [55] and the RIVM NoroNet portal [23] to give fast, deterministic support of clades without the compute cost of full maximum-likelihood trees per query. To bound tree sizes while ensuring newly added local references (setup --rebuild-manifest) are used immediately, --max-refs-per-type 2 selected the two closest reference viruses per genotype by pairwise overlap p-distance. Passing --max-refs-per-type 0 retained all references. Ambiguous IUPAC bases were masked pairwise. Calls were accepted with ≥70% support of the bootstrap and a minimum length of alignment of 170 nt for RdRp or 200 nt for VP1. Other human-infecting norovirus genogroups (GIV, GVIII and GIX) and animal genogroups (GIII, GV–GVII and GX) were detected at genogroup level by default and typed optionally via --type-all-groups, though only GI and GII were validated. A missing-reference warning was recorded for calls of norovirus GII.4 with <70% support of the variant or <94.0% identity to the nearest reference. Immunotypes A–L and evolutionary patterns (static or evolving) [7] were assigned to human norovirus GI and GII genotypes only.

For dual typing of sapovirus, 144 VP1 and 82 RdRp reference viruses covering complete regions were curated from Zhao et al. [6] (Supplementary Methods S2). Calls were assigned based on uncorrected pairwise nucleotide p-distance [56], with cut-offs of <0.161 for genotype and <0.503 for genogroup in VP1, and <0.266 for P-type and <0.531 for P-group in RdRp. Sequences above the cut-off were returned as untypeable. For each call of sapovirus, the 95% Wilson confidence interval of the observed distance was returned alongside the second-closest type and the gap of distance between the top two matches. A warning was added whenever that confidence interval included the cut-off or a competing type fell below the cut-off. All P-types of sapovirus RdRp were treated as provisional.

To screen for novel genotypes in CaliciTyper novel, the mean + 2 × SD patristic distance of Chhabra et al. [5] was applied to norovirus using IQ-TREE. Where IQ-TREE is absent at runtime, CaliciTyper emits a warning and falls back to neighbour-joining patristic distances (--novel-distance nj), which reduces sensitivity for RdRp and genogroups. For VP1 of sapovirus, the published interval of Zhao et al. [6] (0.161 < p ≤ 0.503) was applied, while RdRp of sapovirus was left unscreened. Alignments of ≥5,000 nt with ≥500 informative sites and ≤5% ambiguous bases were required for recombination screening in CaliciTyper recomb. All seven methods of OpenRDP [48,57–64] were run with Bonferroni-adjusted p < 0.05 filtering. Breakpoints within 250 nt were merged and evaluated with bootstrapped flanking nearest-neighbour TN93 segment support (segment_support()). Events were placed into five tiers of evidence: “strong” (≥3 agreeing methods and distinct parents with normalised distinctness min(1.0, TN93 / 0.10) >= 0.5, equivalent to pairwise TN93 >= 0.05), “likely”, “possible”, “weak” or “none”. A parental-role warning was appended whenever supporting methods placed the query primarily as a parent. The flanking-support gate for strong calls was removed after calibration of the module on 13 discordant sequences of sapovirus [6] (Supplementary Methods S1).

In CaliciTyper antigenic, input was restricted to complete VP1 sequences of norovirus GII.4 using a match of ≥0.30 to short peptide motifs against a GII.4 VP1 reference. Non-GII.4 genotypes such as GII.17 were refused unless --skip-input-check was passed. Queries were aligned to the 540-amino-acid GII.4 Sydney_2012 (JX459908.1), or to a user-supplied post-2024 GII.4 sequence passed via --anchor and --reference under --unaligned. Variable epitopes A, C, D, E and G, conserved epitopes F and I [8], coevolving pairs of residues [9], loop indels and mean BLOSUM62 scores of amino-acid changes were annotated. Sequences of the protruding (P)-domain dimer (226–520 aa) were optionally exported. An antigenic-site alert was assigned to sequences with ≥18 differences of amino acids in VP1 and ≥2 mutated sites among A, D, E or G. Full settings of parameters and rules for edge cases are provided in Supplementary Methods S1.

### Benchmark datasets, validation strategy and performance metrics

Datasets of references and test panels are summarised in Table 3, and definitions of metrics are given in Table 4. Proportions were reported with 95% Wilson confidence intervals, or exact k/n counts where n ≤ 15. To prevent test sequences from duplicating reference viruses in CaliciTyper, the 509 versioned (476 unique base) GenBank accessions of reference dataset v0.8.1 (662 records across regions) were matched against the 5,986 sequences of the February 2024 GenBank panel (zhuzhanji/NorovirusGenotyping [1,2]). Exactly 328 overlapping accessions (5.5%) were excluded for independent testing, leaving 5,658 sequences outside the reference set (94.5%). During leave-one-out (LOO) and leave-one-genotype-out (LOGO) tests, each held-out reference virus or genotype was removed from the database prior to alignment of sequences and building of trees without altering installed files. To test robustness of typing to noisy HTS consensus assemblies (stress_test_hts_consensus.py), held-out reference sequences of human norovirus GI/GII and sapovirus were perturbed with contiguous internal N-dropout blocks (10%, 20% and 30% of sites) and random IUPAC ambiguity codes (1%, 5% and 10% R/Y/S/W/K/M). For *in-silico* PCR (Supplementary Results S5, Table S2A), 45 non-qPCR assays of genotyping (43 norovirus and 2 sapovirus) were extracted from the 5,658 non-reference templates. Opposing primers were matched with IUPAC or deoxyinosine codes and up to three mismatches per primer, provided the final two bases of the 3′ end matched exactly. Five routine RT-qPCR assays for norovirus GI and GII were tested with primer-plus-probe matching across all ≥2 kb GenBank templates in the full panel of 5,986 sequences, allowing ≤3 primer mismatches with a 2-nt 3′ clamp and ≤2 probe mismatches without modelling melting temperatures of hydrolysis or MGB probes. All GenBank GII records, including porcine GII.11/18/19, were retained in the GII bucket.

**Table 3.** Data-partition matrix summarising reference sets, calibration panels, hold-out benchmarks and independent evaluation datasets.

| **Dataset / panel** | **Size (n)** | **Overlap with v0.8.1** | **Role & QC notes** |
|---|---|---|---|
| Reference dataset (v0.8.1) | 662 records (509 versioned / 476 unique base accs) | 100% (reference) | Curated from Chhabra et al. [5] & Zhao et al. [6] (144 SaV VP1, 82 SaV RdRp); file-verified |
| GenBank *Caliciviridae* panel (Feb 2024) [1,2] | 5,986 unique accs | 328 (5.5%) | Comparator concordance, RT-qPCR specificity (all ≥2 kb) & 0.30 GII calibration; unfiltered diversity |
| Non-reference GenBank subset | 5,658 templates (213 RIVM SaV) | 0 (0%) | Independent 44-assay *in-silico* PCR & non-ref SaV concordance (328 ref accs excluded) |
| Human NoV GI/GII LOO & LOGO | 270 LOO; 45 VP1 / 51 RdRp LOGO; 123 temporal | Held out | Hold-out recovery & novelty validation (≥2 refs/type for LOO; non-NA clusters for LOGO) |
| Sapovirus LOO, truncation & single-ref | 199 multi-ref (38 dual); 5,824 slices; 6 VP1 / 5 RdRp single-ref | Held out | Hold-out truncation & novelty (18 refs <1,200 nt excluded from slicing; single-ref scored separately) |
| Synthetic HTS perturbation stress test | 270 NoV + 199 SaV refs × 7 levels (3,283 evals) | Held out | Noisy consensus stress test (10–30% internal N-dropouts & 1–10% IUPAC R/Y/S/W/K/M) |
| Simulated NoV Region C amplicons [3,4] | 1,067 (1,057 with expected type) | 0 (simulated) | Independent ground-truth test (330–344 nt error-free G1SK/G2SK amplicons) |
| Synthetic recombination alignments | 9 alignments + 1 coord. test | 0 (simulated) | Verification controls (planted breakpoints, negatives, short-tract & low-info) |
| Zhao et al. Table 3 discordant SaV [6] | 13 (12 pos, 1 neg JN420370) | Query excluded | Recombination tier calibration (not independent; informed removing flanking-support gate for strong) |
| Independent recomb control panel | 20 (17 ≥5 kb assessed: 8 pos, 9 neg) | 0 vs Zhao Table 3 | Small independent test (Table S5; 3 partials <5 kb excluded as insufficient_sequence) |
| Clinical NoV GII.4 VP1 CDS | 12 complete CDS (539–540 aa) | 0 (0%) | Workflow verification (antigenic --unaligned + P-domain dimer export; non-phenotypic) |
| Prospective post-Feb 2024 GenBank panel | 19 genomes (8 GII.4, 3 2025 GII.17, 8 SaV) | 0 (post-dates v0.8.1) | Preliminary independent test (missing-ref warnings, type & GII.4 antigenic guard) |

**Table 4.** Definitions of performance metrics used across all benchmarks (proportions reported with 95% Wilson score confidence intervals).

| **Metric** | **Formal definition** | **Notes / withheld assignment handling** |
|---|---|---|
| Concordance | Agree_both / N_both_assigned | Inter-tool agreement with legacy RIVM comparator; distinct from accuracy where taxonomy updated |
| Accuracy | N_correct / N_eligible | Evaluated against known ground truth (simulations, LOO) or adjudicated current schemes (Chhabra et al. [5] / Zhao et al. [6]) |
| Recovery (LOO) | N_accepted_correct / N_held_out | Held-out reference virus passes acceptance thresholds and matches true reference label |
| Withheld assignment | N_declined_or_untypeable / N_eligible | Fails acceptance threshold (<70% boot, <min-sites, or sapovirus p ≥ cut-off returning untypeable); not a misassignment |
| Misassignment (LOO) | N_accepted_wrong / N_held_out | Passes acceptance thresholds with a type label different to the true held-out reference type |
| Call rate | N_accepted / N_eligible | Fraction of eligible templates passing all acceptance thresholds |
| Accepted precision | N_accepted_correct / N_accepted | Correctness restricted to accepted calls; withheld assignments excluded from numerator and denominator |
| Sensitivity (novelty / recomb) | TP / (TP + FN) | Fraction of true novel lineages or true recombinants flagged at the stated threshold |
| Specificity | TN / (TN + FP) | Fraction of known lineages or true non-recombinants not falsely flagged |
| PPV (positive predictive value) | TP / (TP + FP) | Fraction of flagged calls that are true positives |
| FPR (false-positive rate) | FP / (FP + TN) = 1 − Specificity | Fraction of true negatives falsely flagged |

## Results

A consolidated summary of all benchmark datasets, including exact counts, 95% Wilson confidence intervals and F1 scores, is provided in Table 5. Detailed data for each assay and accession are provided in Tables S1–S9.

**Table 5.** Summary of CaliciTyper validation performance across concordance, hold-out, HTS perturbation, amplicon, recombination and prospective benchmarks (all proportions reported with 95% Wilson confidence intervals; small denominators n ≤ 15 shown as exact k/n counts).

| **Benchmark / evaluation** | **Dataset (n)** | **Primary metric** | **Result (exact count; 95% CI)** | **Secondary notes / withheld assignments** |
|---|---|---|---|---|
| Norovirus vs RIVM concordance | GenBank panel (5,986; 4,295 norovirus) | Genogroup / VP1 / RdRp / GII.4 variant agreement | 98.4% genogroup; 99.5% VP1 (4,023/4,042; 99.3–99.7%); 99.8% RdRp (3,780/3,787; 99.6–99.9%); 96.2% GII.4 var | Micro-F1 = 98.9% (VP1), 98.8% (RdRp), 93.7% (GII.4 var); macro-F1 = 94.7% (VP1, 39 types; 96.1% n ≥ 5) & 99.0% (RdRp, 61 types; 99.1% n ≥ 5); 11/19 VP1 diffs = Chhabra et al. [5] GIX.1/GVIII.1 updates; remaining 15 diffs = 8 VP1 (all withheld at 0% support) + 7 RdRp (Table S3) |
| Sapovirus vs RIVM concordance | Non-reference GenBank sapovirus (213) | Sapovirus VP1 agreement | 95.7% (198/207; 91.9–97.7%) | 6 unassigned/untypeable; all 20/285 all-panel diffs = Zhao et al. [6] reclassifications (Table S3) |
| Norovirus GI/GII LOO recovery | Human norovirus references (270) | Recovery / misassignment | 99.3% (268/270; 97.3–99.8%); 0 misassignments (0.0–1.4%) | 2 divergent GII.P4 refs withheld below 70% bootstrap (267/270 [98.9%] in v0.8.1 file-order baseline; Fig. S3) |
| Sapovirus dual LOO & GenBank yield | Dual sapovirus refs (38); GenBank sapovirus (510 CaliciTyper / 515 RIVM) | Dual LOO recovery; GenBank VP1 vs stratified RdRp yield | 94.7% LOO (36/38; 82.7–98.5%; 36/36 correct, 0 errors); GenBank 91.0% VP1 (464/510) vs 44.9% RdRp (229/510 overall; 96.2% [229/238] RdRp-spanning; 55.1% [188/341] ≥5 kb) | 5 RIVM-only records = divergent 5.6–7.9 kb animal/bat sapoviruses (<100 nt BLASTn HSP); 14/45 P-types lack complete RdRp refs; 10/224 (4.5%) intra-genogroup discordant dual calls (10/10 flagged competing P-type <0.266; RdRp provisional) |
| Synthetic HTS consensus perturbation | Held-out GI/GII norovirus (270) & sapovirus (199) × 7 levels (3,283 evals) | Accepted precision / recovery across 10–30% N-dropout & 1–10% IUPAC | 100.0% precision (0/3,283 misassignments); NoV VP1 100.0%; NoV RdRp 97.2–100.0%; SaV RdRp 94.4%; SaV VP1 82.7–84.3% | Pairwise masking preserved precision without misassignment; ONT indels not modelled in alignment-only run (Table S9) |
| Norovirus LOGO novelty | Held-out genotypes (45 VP1 / 51 RdRp) | Sensitivity / specificity | VP1: 95.0% sens (151/159; 90.4–97.4%), 94.5% spec; RdRp: 63.9% sens (99/155; 56.1–71.0%), 93.1% spec | Closely related GII P-types absorbed by neighbouring clades (Fig. 2(b), Fig. S4) |
| Sapovirus single-reference novelty & truncation | Single-reference types (6 VP1, 5 RdRp); fragments (5,824 slices) | Single-reference types flagged untypeable; slice recovery | VP1 single-reference: 6/6 vs RdRp: 0/5; slices: 83.5% VP1 (2,971/3,556; 0 errors) vs 93.9% RdRp (1,894/2,016; 8 errors at 10–26% cov.) | Sapovirus RdRp 0.266 cut-off overlaps inter-type pairs (min 0.094); RdRp novelty disabled (Fig. S5, Table S1) |
| Recombination calibration & small independent test | Zhao et al. [6] sapovirus (13); independent panel (20; 17 ≥5 kb) | Calibration strong; independent likely/strong sens / spec / PPV | Calibration: 12/12 strong, control JN420370 possible; Independent: 87.5% sens (7/8; 52.9–97.8%), 77.8% spec (7/9; 45.3–93.7%), 77.8% PPV | 3 partial records (<5 kb) excluded; 6/6 simulations rejected; 2 parental prototypes flagged strong; possible spec = 11.1% (Table S5) |
| *In-silico* genotyping PCR (default 170/200 nt) | 44 amplified assays on 5,658 non-ref templates | Passing assays (≥172 nt trimmed) & accepted precision | 38/44 assays recovered at 98.8–100.0% precision; dual GII PolCap 72.0% call rate / 99.9% prec. (F1 = 83.6%); GI PolCap 84.3% / 99.4% (F1 = 90.9%) | Region D (214 nt trimmed) raised GII.4 variant call rate from 53.6% (Region C) to 79.8%; sapovirus assays 100.0% prec.; 86–98 nt RT-qPCR products fall below typing limits (specificity in Fig. S8 & Table S8; Tables S2A–B) |
| Simulated norovirus Region C | Simulated 330–344 nt amplicons (1,057) | Accepted precision / call rate | 99.9% precision (917/918; 99.4–100.0%) at 86.8% call rate (F1 = 92.9%) | 70% bootstrap withheld 12/13 errors (Fig. 3(c), (d)); Nextclade CLI v3.30.0 experimental VP1: 99.0% prec. (1,042/1,052; 10 errors, all QC good), 99.5% call rate, 2.02 s |
| Preliminary prospective 2024–2026 genomes | 19 post-Feb 2024 GenBank genomes | Genotype accuracy; missing-reference warning; 0.30 GII.4 guard | 19/19 genotype accuracy (8 GII.4, 3 GII.17[P17], 8 sapovirus); 7/7 divergent post-Sydney GII.4 flagged (0 false warnings); 8/8 GII.4 passed, 3/3 GII.17 & 8/8 sapovirus refused | 3/8 post-Sydney GII.4 withheld (rejected); 4 placed on legacy labels with variant_reference_missing_risk (Table S4) |

### Dual typing accuracy and concordance across norovirus and sapovirus

Classification accuracy compared to the RIVM Norovirus Typing Tool was calculated across all 5,986 unfiltered *Caliciviridae* sequences from GenBank, with a clear distinction between concordance and accuracy under current nomenclature (Table 5, Figs S1 and S2). Across sequences classified by both tools, concordance reached 99.5% for norovirus VP1 (4,023/4,042; 19 differences) and 99.8% for norovirus RdRp (3,780/3,787; 7 differences). Macro-averaged F1 reached 94.7% across all 39 norovirus VP1 types (96.1% for types with n ≥ 5) and 99.0% across all 61 norovirus RdRp types (99.1% for n ≥ 5; micro-F1 and per-level summaries in Table 5). Concordance was 96.2% for represented GII.4 variants and 95.7% for non-reference sapovirus VP1 (198/207). When each discrepancy was compared with current taxonomy, systematic disagreements with RIVM matched documented updates (Table S3). As per Chhabra et al. [5], 11 of the 19 norovirus VP1 differences represented reclassified GIX.1 (formerly GII.15) alongside genotype GVIII.1. Likewise, all 20 genotype-level differences of sapoviruses corresponded to reclassifications of legacy GII.5 and GII.7 viruses as per Zhao et al. [6] (Fig. S6(c)). The remaining 15 discordant norovirus calls comprised 8 short or partial VP1 fragments, all withheld at 0% bootstrap support under the 70% threshold, and 7 RdRp sequences (3 withheld at 13–35% support and 4 closely related GII.P6/GII.P7 sequences). Six very short non-calicivirus sequences below 100 nt were left unassigned.

In leave-one-out testing with query-distance-ranked reference selection (--max-refs-per-type 2), 99.3% of human norovirus GI and GII reference viruses (268/270) and 94.7% of dual-region sapovirus reference viruses (36/38) were recovered (Table 5, Fig. S3, Supplementary Results S2). No misassignments occurred in either genus. In the synthetic HTS consensus stress test, zero misassignments occurred across all 3,283 held-out evaluations under 10–30% contiguous internal N-dropouts and 1–10% random IUPAC ambiguities (Table 5, Table S9, Supplementary Results S8). Accepted precision remained 100.0% across every level, with recovery of 100.0% for human norovirus VP1, 97.2–100.0% for norovirus RdRp, 94.4% for sapovirus RdRp and 82.7–84.3% for sapovirus VP1. Among the 515 GenBank records labelled as sapovirus by RIVM NoroNet, CaliciTyper assigned 510 to sapovirus genogroups. The remaining five records were divergent 5.6–7.9 kb animal or bat sapoviruses (MT138019.1 and MT138022.1–MT138025.1) whose best nucleotide BLASTn alignments spanned 55–87 nt below the 100 nt gate (Table S3). Across the 510 assigned sapovirus records, overall capsid typing yield (91.0%, 464/510) was more than double overall polymerase typing yield (44.9%, 229/510, Fig. 2(b)). Stratification by genomic coverage showed that 96.2% of templates aligning ≥100 sites to curated RdRp references (229/238, with 9 untypeable) and 55.1% of near-complete genomes ≥5 kb (188/341) were typed in RdRp. This demonstrates that the 44.9% overall yield reflects both VP1-only partial GenBank records and incomplete reference coverage across 14 of 45 recognised sapovirus P-types. Among 224 dual-typed sapoviruses, all 10 intra-genogroup discordant calls (4.5%) carried competing-P-type warnings below the 0.266 cut-off.

**Fig. 2.**
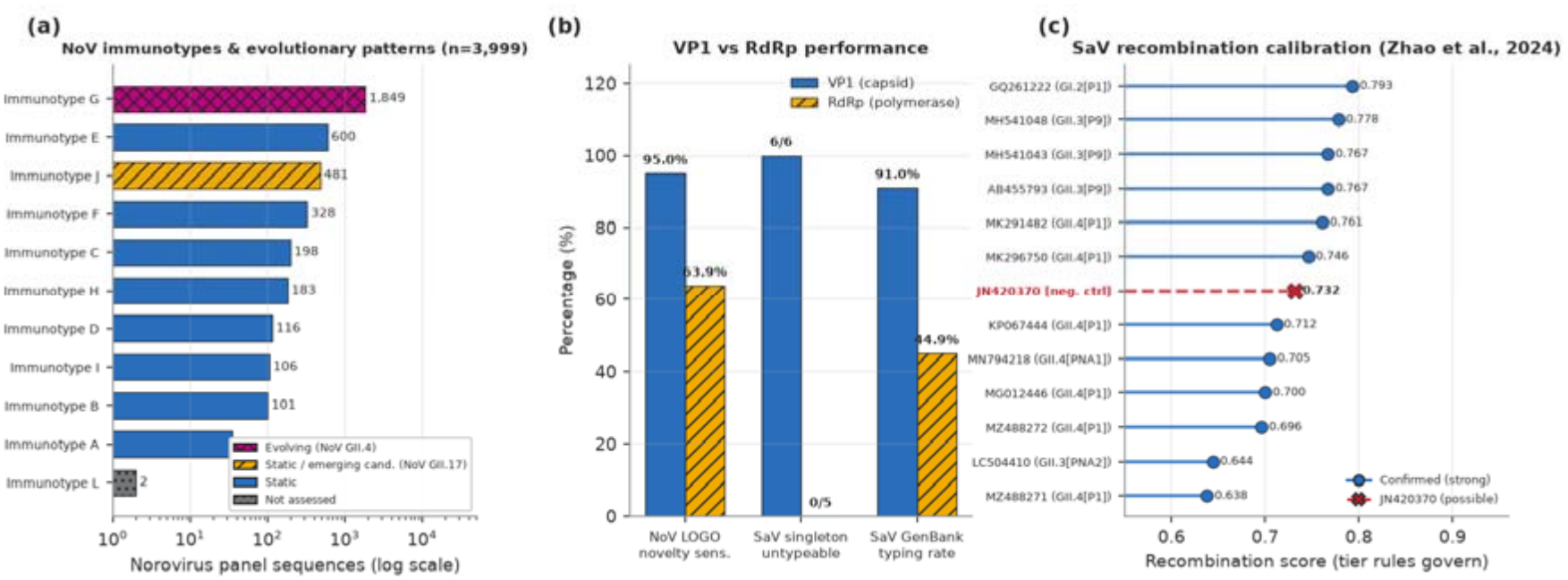
VP1 outperforms RdRp for novel genotype detection in both genera. (a) *Norovirus* VP1 sequences in the 5,986-record GenBank panel grouped by proposed immunotype (A–L, porcine GII.11/18/19) [7] and evolutionary pattern (evolving, static_emerging_candidate, static or not_assessed; log scale). (b) Comparison of capsid (VP1, solid blue) versus polymerase (RdRp, hatched amber) performance across norovirus leave-one-genotype-out novelty sensitivity (95.0% vs 63.9%), sapovirus single-reference novelty detection (6/6 vs 0/5 flagged untypeable, raw counts) and GenBank sapovirus typing rate (91.0% vs 44.9%). (c) Calibration of calicityper recomb across the 13 discordant sapovirus sequences from Zhao et al. [6], showing all 12 confirmed recombinants called strong (solid stems, circles) while the non-recombinant control JN420370 remained possible (dashed stem, cross) despite outscoring six strong recombinants (independent validation in Table S5).

Human norovirus GI and GII VP1 capsids in the GenBank panel were mapped onto Immunotypes A–L alongside their published evolutionary patterns [7] (Fig. 2(a)). All sapovirus records were excluded from assignment of norovirus immunotypes (Supplementary Results S6). Identical typing results were obtained when the full panel was re-run with one or eight threads and in an independently rebuilt Linux environment.

### Capsid VP1 outperforms polymerase RdRp for detecting novel genotypes

Hold-out validation revealed higher sensitivity for detection of novel VP1 genotypes compared to novel RdRp genotypes in both genera (Fig. 2(b), Figs S4 and S5). When entire norovirus genotypes were excluded from the reference set, 95.0% of unseen VP1 genotypes were detected with 94.5% specificity based on the patristic-distance threshold of Chhabra et al. [5] (Table 5, Supplementary Results S2). In contrast, norovirus RdRp showed a lower sensitivity of 63.9% with 93.1% specificity due to clustering of closely related GII polymerases (GII.P4, GII.P12, GII.P17, GII.P24, GII.P31 and GII.P40) within neighbouring P-types.

A similar boundary was observed in sapovirus distance thresholds. Recomputed pairwise distances were in line with the published cut-off of Zhao et al. [6] for 31 of 32 VP1 genotypes and 19 of 20 RdRp P-types (Fig. S6(a), (b)). The 0.161 cut-off for sapovirus VP1 separated all multi-reference genotypes and flagged every genotype represented by a single reference virus (6/6) as untypeable. In the case of sapovirus RdRp, the 0.266 cut-off overlapped with distances between distinct P-types down to 0.094, so none of the single-reference P-types were flagged (0/5, Fig. 2(b)). Novelty screening for sapovirus RdRp was therefore disabled in CaliciTyper. Across truncated sapovirus gene fragments (150–1,200 nt), 83.5% recovery with zero misassignments was obtained for VP1 across all lengths (Fig. S5, Table S1, Supplementary Results S3). For sapovirus RdRp, 93.9% recovery was achieved, though eight misassignments occurred on very short fragments covering less than a quarter of the polymerase.

### Recombination screening detects epidemic-associated chimeras

During calibration (Supplementary Results S4), CaliciTyper recomb passed all nine synthetic controls with accurate junction coordinates for each genus. All 12 confirmed sapovirus recombinants from Zhao et al. [6] were recovered as strong. The non-recombinant sea-lion control JN420370 remained possible, although its continuous score exceeded six strong recombinants (Fig. 2(c)).

Independent performance was evaluated on a small separate panel of 20 controls comprising empirical recombinants and non-recombinants from both genera alongside simulations without recombination (Table 5, Table S5). Three partial sequences from GenBank below 5,000 nt were excluded due to insufficient length. Across the 17 full-length controls, likely or strong calls reached 87.5% sensitivity, 77.8% specificity and 77.8% positive predictive value. All five full-length epidemic norovirus recombinants (GII.4_Sydney[P31], GII.4_Sydney[P16], GII.2[P16], GII.6[P7] and GII.12[P16]) and two of three sapovirus recombinants were recovered. All six simulations without recombination stopped at possible and the norovirus GI.1[P1] Norwalk prototype stopped at weak, yielding zero false positives for likely or strong. Two ancestral parental prototypes, namely norovirus GII.4[P4] Lordsdale and sapovirus GI.1[P1] Manchester, were called strong when aligned with their recombinant descendants. A lower threshold of possible reduced specificity to 11.1%. This suggests that possible calls are not suitable to report confirmed recombination.

Alt-text: Three-panel figure: (a) log-scale horizontal bar chart of norovirus immunotypes and evolutionary patterns; (b) grouped VP1 versus RdRp bars comparing novelty sensitivity and typing rate across norovirus and sapovirus; (c) lollipop plot of sapovirus recombination scores showing non-recombinant control JN420370 outscoring six strong recombinants.

### CaliciTyper can genotype routine amplicons used for surveillance

To establish realistic length constraints on fragments for amplicon surveillance, 45 published genotyping assays (43 norovirus and 2 sapovirus) were tested *in-silico* in 5,658 non-reference GenBank templates (Fig. 3(a), (b), Fig. S7, Tables S2A and S2B). After primers were trimmed, Region C amplicons were reduced below 300 aligned sites and returned a 0.0% call rate under a 300 nt minimum (Fig. 3(b)). All 38 assays that passed the default minimum alignment lengths of 170 nt for RdRp and 200 nt for VP1 and spanned ≥172 nt per region after trimming were recovered with 98.8– 100.0% precision (Fig. 3(a)). Ultra-short fragments ≤142 nt remained unassigned (Fig. S7(b), Table S2B).

**Fig. 3.**
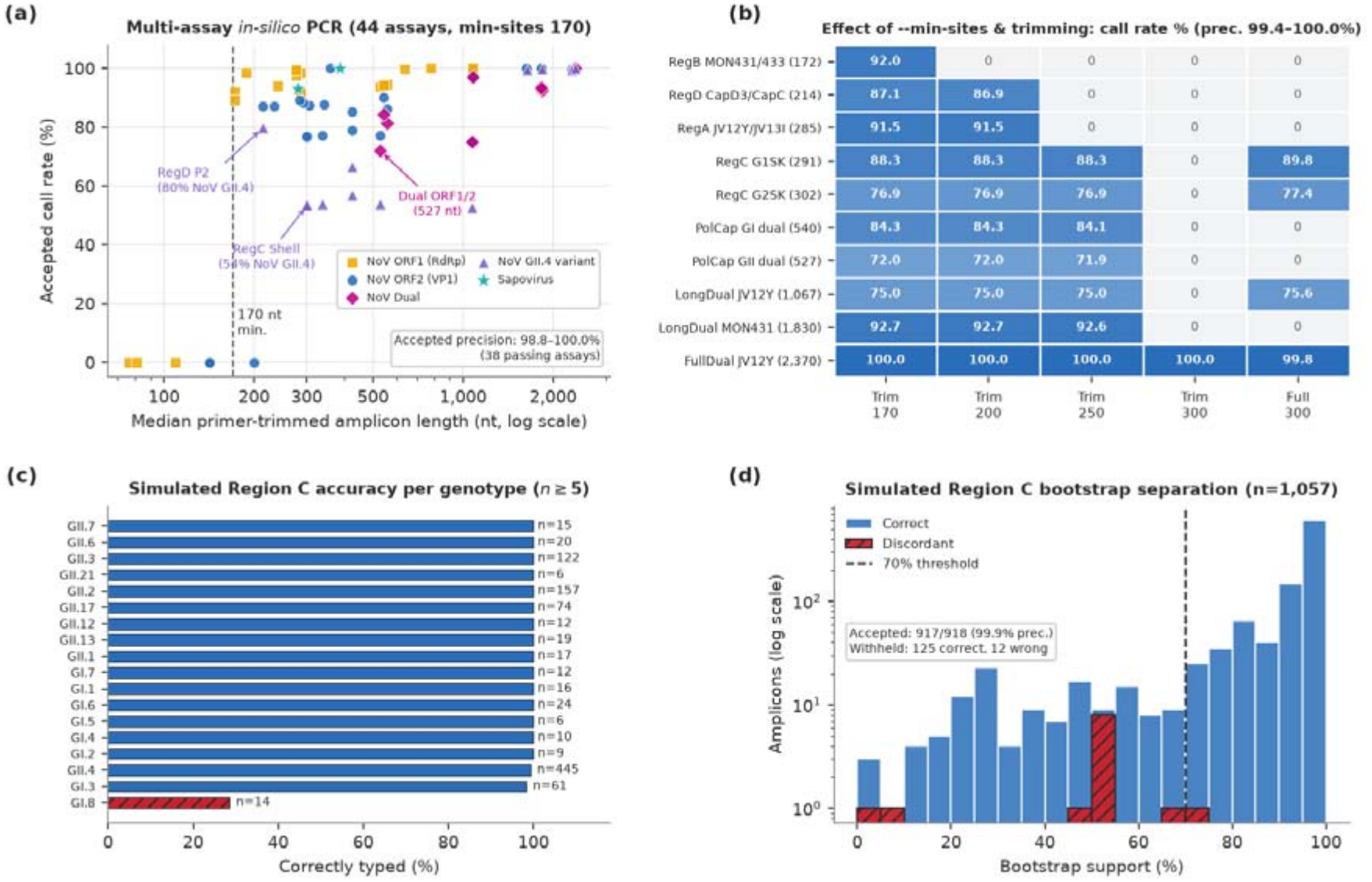
Primer-trimmed amplicons of ≥172 nt were typed at 98.8–100.0% precision. (a) Accepted typing rate (%) versus median primer-trimmed amplicon length (nt, log scale) across 44 amplified genotyping assays (--min-sites 170; marker shapes encode target region; Tables S2A and S2B). (b) Accepted typing rate (%) heatmap across 10 routine norovirus assays comparing primer-trimmed viral target sequences (170–300 nt) with untrimmed amplicons (300 nt). (c) Independently simulated 330–344 nt norovirus Region C typing accuracy per expected genotype (n ≥ 5; bars <90% red hatched; n = 1,057 [3,4]). (d) Simulated Region C bootstrap support histogram (%, log scale) separating correct (solid blue) from discordant (hatched red) calls at the 70% threshold (917/918, 99.9% precision). This sets practical fragment-length limits for amplicon surveillance.

Additionally, five routine RT-qPCR diagnostics for norovirus GI and GII (ISO 15216 GI/GII, Kageyama GI/GII and Jothikumar GII) were compared to assess their specificity. *In-silico* primer-plus-probe evaluation across ≥2 kb GenBank templates confirmed genus specificity with zero sapovirus hits, alongside cross-detection of GIX.1 and GIV by routine GII assays. Full per-assay sensitivity and cross-reactivity results are presented in Fig. S8, Table S8 and Supplementary Results S5.

In terms of typing resolution, performance varied with choice of primers and target region (Table 5, Table S2B). Both major norovirus RdRp assays (Region A and Region B) exceeded call rates of 91% with ≥99.9% precision. Dual assays across the ORF1/ORF2 junction (MON431/G2SKR and MON432/G1SKR) reached ≥99.4% precision and both sapovirus assays reached 100.0% precision. For resolution of norovirus GII.4 variants, Region D (CapD3/CapC, 214 nt trimmed) is shorter than Region C (G2SK, 302 nt); however, targeting the hypervariable subdomain P2 raised variant call rate from 53.6% to 79.8%. Near-full VP1 and long dual amplicons (1.6–2.4 kb) approached 100% in call rate and precision.

Bootstrap calibration (50–95%) was conducted on 1,057 independently simulated norovirus Region C amplicons [3,4]. The 70% threshold excluded 12 of the 13 misclassified amplicons and achieved 99.9% accepted precision with an 86.8% call rate (Fig. 3(c), (d), Fig. S7(a)). Nextclade CLI v3.30.0 was run on the same set of norovirus Region C amplicons as an offline comparator for phylogenetic placement (Table 5, Supplementary Results S5). Since the published v3 catalogue does not contain norovirus or sapovirus datasets, the unreleased experimental VP1 dataset from Nextstrain was used. Nextclade completed in 2.02 s and classified 99.5% of amplicons with 99.0% precision, but all 10 misclassifications were marked as good quality without an uncertainty score for each call.

Alt-text: Four-panel amplicon figure with greyscale-safe markers, hatches and numeric labels: (a) accepted typing rate versus primer-trimmed length across 44 genotyping assays; (b) minimum alignment length heatmap for 10 routine norovirus assays; (c) simulated Region C per-genotype accuracy; (d) log-scale bootstrap separation histogram separating correct calls from discordant calls at the 70% threshold.

### Genotype calls remain accurate on post-2024 variants, while GII.4 variant resolution requires updated references

CaliciTyper was evaluated prospectively on a preliminary independent panel of 19 publicly available 2024–2026 GenBank genomes absent from both v0.8.1 and the February 2024 panel (Table 5, Supplementary Results S7, Table S4). All 19 genomes were assigned the correct genotype. All eight post-Sydney GII.4 variants (San Francisco, Wichita[P4] and Hong Kong) were classified as GII.4 under Immunotype G (evolving), and all three resurgent 2025 Japan GII.17[P17] genomes were typed as GII.17[P17] under Immunotype J. All eight recent human and porcine sapovirus genomes were typed in VP1. Borderline uncertainty was flagged on porcine PZ305700.1 and competing RdRp P-types were flagged across all six dual-typed human sapovirus genomes.

At the GII.4 variant level, three variants diverged from the reference variants with bootstrap support below 70% and were withheld as rejected. Four others were mapped onto legacy GII.4_Sydney or GII.4_New_Orleans reference variants with decreased nucleotide identity (91.7–93.1%). The missing-reference warning flagged all seven divergent post-Sydney variants but did not flag the single Sydney-like genome PQ207946.1 (95.1% nucleotide identity). This suggests that this warning helps detect unrepresented GII.4 lineages until the dataset is updated with new reference variants.

### Optional GII.4 antigenic-site annotation and computational performance

Across complete norovirus VP1 sequences in the GenBank panel, matching short peptide motifs (≥0.30) separated GII capsids (median 0.955, minimum 0.492) from non-GII norovirus genogroups (≤0.093, Fig. 4(a)). Given that VP1 length and P2 loop architecture vary across GII genotypes (530– 550 aa), the default input guard in CaliciTyper antigenic also requires the nearest reference to belong to genotype GII.4. Prospectively, all eight norovirus GII.4 genomes passed with motif matches of 0.736–0.894, whereas all three 2025 GII.17[P17] genomes and all eight sapovirus genomes (11/11 non-GII.4) were refused (Table S4). When the 20 GII.4 reference variants in the reference dataset were aligned to GII.4 Sydney_2012 (JX459908.1), sequence variation was concentrated within the P2 subdomain and variable sites A, C, D, E and G (Fig. 4(b)).

**Fig. 4.**
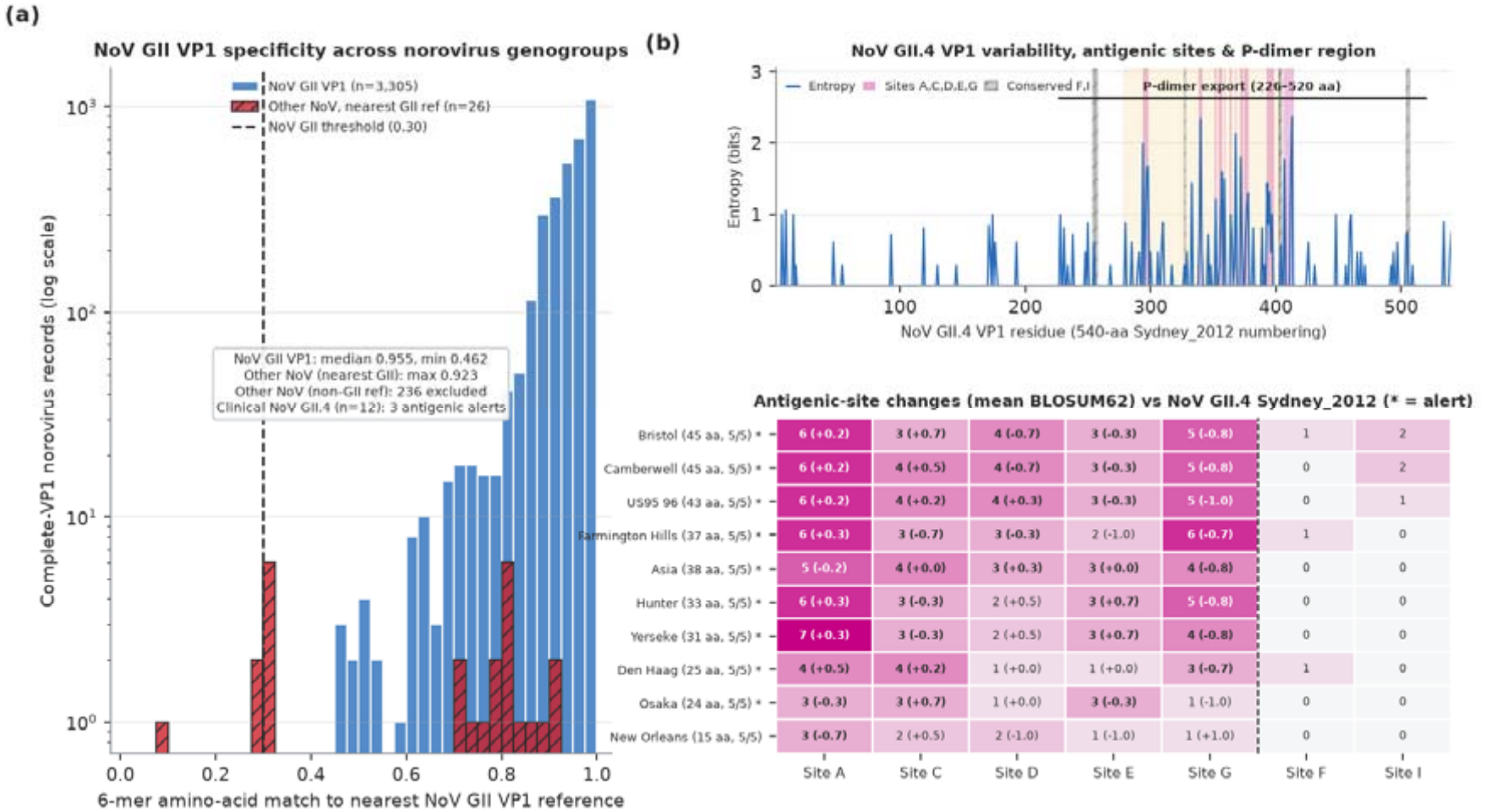
A 0.30 peptide-motif threshold separates norovirus GII VP1 sequences from other genogroups, and GII.4 variation concentrates in the P2 subdomain. (a) Nearest-reference short peptide-motif matching across complete-VP1 norovirus records from the GenBank panel separating GII VP1 sequences (solid blue; median 0.955, minimum 0.492) from other norovirus genogroups matching a GII reference (hatched red; ≤0.093) across the 0.30 threshold (dashed line; log count scale; calicityper antigenic further restricts default input acceptance to genotype GII.4), with clinical GII.4 sequences annotated (n = 12; 3/12 antigenic alerts, yielding two unique protruding [P]-domain dimer sequences). (b) Top: GII.4 VP1 Shannon entropy (540-aa JX459908.1 GII.4 Sydney_2012 numbering) highlighting the P2 subdomain (279–405, dotted amber), variable antigenic sites (A, C, D, E, G; solid magenta), conserved epitopes (F, I; hatched grey) and the exported protruding (P)-domain dimer region (226–520 aa). Bottom: variant-by-site substitution counts and mean amino-acid substitution scores (BLOSUM62; n (score)) relative to GII.4 Sydney_2012 (* = sequence-based antigenic alert; phenotypic antigenic escape requires experimental confirmation).

Prospectively, CaliciTyper antigenic flagged the same seven divergent post-Sydney GII.4 variants with 21–41 amino-acid differences across all five variable sites relative to the bundled 2012 Sydney anchor, while Sydney-like PQ207946.1 remained unflagged. Users evaluating contemporary lineages can also supply a post-2024 GII.4 sequence via --anchor and --reference under --unaligned to avoid anchoring permanently to 2012 Sydney.

Runtime and memory were modest (Table 2). A single genome was typed in 2.36 s with 163 MB of peak memory and 100 genomes in 23.5 s on eight threads with 127 MB. The full panel of 5,986 sequences, including combined novelty screening, was typed in 20.8 min using 426 MB of peak memory on 16 threads. An optional fast-bootstrapping mode reduced runtime by 1.4% at the cost of changing 45 typing decisions, so it was left disabled by default.

Alt-text: Two-panel norovirus GII antigenic figure: (a) log-scale histogram of short peptide-motif matches separating GII VP1 sequences above the 0.30 threshold from non-GII norovirus below 0.093; (b) GII.4 VP1 residue entropy track marking antigenic sites and protruding (P)-domain dimer export coordinates above a variant-by-site substitution and BLOSUM62 heatmap relative to GII.4 Sydney_2012.

## Discussion

In this study, we present a new tool, CaliciTyper, designed for accurate genotyping of norovirus and sapovirus. CalyciTyper demonstrated high concordance with the RIVM Norovirus Typing Tool for typing of norovirus VP1 (99.5%) and RdRp (99.8%). We could recover human norovirus references with a leave-one-out recovery of 99.3% with no misassignment, and all 19 genomes of the preliminary post-2024 panel were correctly assigned to their respective genotypes. These results are highly relevant to public health and environmental virology laboratories that use web portals without fixed versions of their reference databases (Table 1). As shown in this study, the CDC HuCaT portal was down during the assessment. External web services are not always reliable, and they may be down without notice. When separating concordance with RIVM NoroNet from current nomenclature accuracy, the observed systematic discrepancies were consistent with documented updates of taxonomy (Table S3). The updates included the reclassification of previous GII.15 to GIX.1, the addition of genotype GVIII.1 [5] and the update of legacy sapovirus GII.5 and GII.7 clades [6].

In the case of sapovirus, our benchmarking analysis clearly demonstrates an asymmetric performance of capsid and polymerase typing. Typing of VP1 consistently performed down to 150 nt with zero misassignments and clear untypeable calls of all single-reference types. Sapovirus RdRp typing performed reliably wherever curated references were available, and assignments are reported as provisional pending broader reference coverage. While 96.2% of templates with at least 100 sites aligned to curated RdRp references were typed, overall GenBank recovery of RdRp was 44.9%, or 55.1% of near-complete genomes, compared to 91.0% for VP1. The discrepancy likely reflects the overabundance of GenBank submissions of VP1-only partial genomes, and the absence of complete RdRp references for 14 of 45 recognised P-types. The distances of sapovirus P-types overlap below 0.266 (minimum 0.094), making it impossible to screen novel sapovirus P-type sequences. Notably, all 10 intra-genogroup discordant GenBank dual calls, and all six prospectively dual-typed human sapoviruses, were accompanied by warnings of competing P-type matches. *Sapovirus* P-types should therefore be considered as provisional whenever a competing match is below 0.266, or when the 95% confidence interval crosses the threshold. Finally, reduced recovery of 31. fragments of sapovirus VP1 (Supplementary Results S3) may be explained by inclusion of the hypervariable P2 domain.

In terms of the threshold selection, the decision to withhold calls with low support protected precision on short amplicons. Using a 70% threshold on simulated Region C amplicons, 99.9% accepted precision was achieved with an 86.8% call rate. Withheld results are explicitly shown as low support or insufficient overlap, instead of confident assignment. Rejected calls of norovirus are returned with the top candidate along with its shortfall and triggered novel genotype screening. Untypeable calls of sapovirus flag sequences over the thresholds of Zhao et al. [6], whereas non-assessable calls denote incomplete regions or disabled sapovirus RdRp novelty. Nextclade CLI v3.30.0 preferred call rate over uncertainty of each call on the experimental VP1 dataset, which resulted in 10 errors that were all marked as good quality. Call rate alone would overstate performance, and. we recommend that both call rate and accepted precision be reported together when benchmarking genotyping tools.

Where bundled references lacked tested post-2024 lineages, genotype calls for emerging GII.4 variants were still accurate. Variant labels, however, still depended on the bundled references. Where a warning about a missing reference was generated, identity to the closest reference should be checked, antigenic-site annotation run and a phylogenetic check of placement should be carried out before accepting legacy Sydney or New Orleans variant labels. Alternatively, vetted local references can be added to a copy of the database and then checked using a rebuilt manifest.

Careful interpretation is also needed for recombination screening. The recombination module demands alignments with at least 5,000 nt of length, with no more than 5% of ambiguous bases, an isolated numpy<2 OpenRDP environment and ∼20–50 min for each alignment of 9 genomes. While scanning by triplet can find real recombination, it cannot distinguish parental sequences from recombinant ones [57] (such as Lordsdale and Manchester genomes, which were called as strong). The likely and strong calls are to be used only as a screening tool for manual flanking-region phylogeny, as in SimPlot or RDP5, while looking for parental-role warnings.

When annotating antigenic sites, the same considerations apply: limiting the default input to norovirus GII.4 sequences to avoid mapping non-GII.4 (such as GII.17) sequences to GII.4 loop coordinates, and allowing custom post-2024 anchor references to avoid saturating alerts against a 2012 reference. Nevertheless, Kendra et al. [9] found a ∼22% (51/234) false-positive rate for intervariant pairs of VP1 sequence with a difference of at least 18 amino acids. Thus, sequence alerts based on BLOSUM62 scores and exported protruding (P)-domain dimers can only be used to describe changes in the VP1 sequence and not to infer immune escape, altered binding or vaccine relevance without experimental data such as neutralisation assays and histo-blood group antigen (HBGA)-blockade assays.

Our *in-silico* PCR sweep also informs the input preparation and choice of routine assays. CaliciTyper requires assembled consensus FASTA contigs or amplicons of 100 or more unambiguous ACGTU bases. Region C amplicons were reduced to less than 300 nt by primer trimming. The default thresholds of 170 nt and 200 nt for RdRp and VP1, respectively, were set so that primer-trimmed dual ORF1/ORF2 and Region A–D amplicons (≥172 nt) could be retrieved cleanly. Resolution of the GII.4 variants was much better by targeting P2-spanning Region D or near-full length VP1 amplicons (1.6–2.4 kb) than by Region C amplicons.

Several caveats should be noted about this study. CaliciTyper is restricted to consensus FASTA files, so it is not possible to deconvolve raw reads or mixed infections. As a result, read-level tools such as NorotyperII or MGtree should be run first [37,38]. We demonstrated that zero misassignments occurred under internal N-dropouts of 10–30% and 1–10% IUPAC ambiguities in our synthetic perturbation test (Table S9). Nonetheless, Oxford Nanopore homopolymer indels and real clinical or wastewater assemblies were not tested directly. Consequently, the observed amplicon call rates may be a best-case scenario. Our comparison to Nextclade was limited to simulated Region C amplicons due to Nextstrain norovirus datasets still being experimental, and there is no sapovirus parity. We could not test CDC HuCaT offline. Typing of sapovirus RdRp is also limited due to limited reference coverage and overlapping distances of P-types. Both the prospective post-2024 panel (n = 19) and the independent recombination panel (n = 17) are small preliminary studies with wide confidence intervals. Finally, the GenBank panel from February 2024 was reused in concordance, RT-qPCR specificity and 0.30 peptide-motif threshold calibration (Table 3).

In future releases of the reference dataset, emerging post-2024 GII.4 variants (San Francisco, Wichita and Hong Kong) will be included along with additional complete reference sequences of sapovirus RdRp. Additional benchmarking studies could also assess the export of protruding (P)-domain dimers in emerging non-GII.4 lineages [65] and the performance of CaliciTyper on real clinical and environmental HTS assemblies. Overall, CaliciTyper provides a reproducible offline method for typing of norovirus and sapovirus consensus sequences under the current nomenclature against a validated reference dataset, replacing ad-hoc web-based typing with standardised offline workflow for routine surveillance, environmental virology and outbreak investigation. As reference coverage expands, the same framework will extend to other caliciviruses and support harmonised typing across laboratories.

## Supporting information

Supplementary_results_S1_S8

## Author statements

### Author contributions

A.H.F.: Conceptualisation, Methodology, Formal analysis, Writing – original draft. A.R. : Writing – review and editing; F.C : Writing – review and editing; S.K. and P.D.C.: Supervision, Writing – review and editing, Funding acquisition

### Ethical approval

Not applicable. This study used only publicly available database sequences and simulated datasets; no experimental work involving humans or animals was undertaken.

### Consent for publication

Not applicable. No personal or identifiable data of any individual are included.

## Acknowledgements

The authors acknowledge the contribution of Yang Liu, the diploma student who initially drafted the core architecture of the norovirus genogroup and genotype assignment during his studies at UCD. Additionally, we are grateful of the support from Rafal Rokicki and Winnie Ryan of University College Dublin High-Performance Computing (UCD HPC) for computational support on the UCD ‘Sonic’ cluster, as well as Dr Paul Cormican of Teagasc, who provided initial technical support for the *in-silico* PCR comparison. We would like to thank Dr Enriqueta García Gutiérrez for her scientific support. Google Antigravity models Gemini 4 Carbon and Hydrogen were used to containerise the tool, extract text from documents, compile tables and structure the Supplementary file. The authors reviewed and take full responsibility for all code, data and text.

