## Supplementary_results_S1_S8 for "CaliciTyper: a command-line tool for dual genotyping and genomic surveillance of noroviruses and sapoviruses"

**ORCIDs:**

Amy H. Fitzpatrick, [0000-0002-1883-0489]; Agnieszka Rupnik, [0000-0001-7937-7617]; Fiona Crispie, [0000-0002-3590-673X]; Sinéad Keaveney, [0000-0002-8726-0328]; Paul D. Cotter, [0000-0002-5465-9068]

#### Affiliation

[1] School of Veterinary Medicine, University College Dublin, Belfield, Dublin 4, Ireland

[2] Shellfish Microbiology, Marine Institute, Rinville, Oranmore, Co. Galway, Ireland

[3] Food Biosciences, Teagasc Food Research Centre, Moorepark, Fermoy, Co. Cork, Ireland

[4] APC Microbiome Ireland

[5] VistaMilk, Ireland

#### Corresponding author and email address

Amy H. Fitzpatrick (amy.fitzpatrick@ucd.ie)


Companion supplementary tables (Tables S0–S9) are provided separately as a combined multi-tab Excel workbook (CaliciTyper_Supplementary_Tables.xlsx; Supplementary Material 2):

- Table S0. Abbreviations and specialised terms.
- Table S1. Multi-reference sapovirus truncation calls across minimum alignment-coverage thresholds (Fig. S5(b)).
- Table S2A. Primer sequences, target regions, expected sizes and sources for the 45 *Caliciviridae* genotyping assays evaluated in-silico.
- Table S2B. Accepted call rate and accepted precision across 44 amplified genotyping assays on 5,658 non-reference GenBank templates.
- Table S3. Category-by-category adjudication of discrepancies between CaliciTyper (v0.8.1) and the RIVM NoroNet typing tool.
- Table S4. Prospective 2024–2026 GenBank evaluation (n = 19 genomes).
- Table S5. Outcomes for the 20-control independent recombination benchmark.
- Table S6. Canonical 540-aa norovirus GII.4 VP1 coordinates (JX459908.1) annotated by calicityper antigenic.

- Table S7. Head-to-head comparison of CaliciTyper (v0.8.1) and Nextclade CLI (v3.30.0) on 1,057 simulated norovirus Region C amplicons.
- Table S8. In-silico primer-plus-probe genogroup specificity of five routine norovirus GI/GII RT-qPCR assays (Fig. S8).
- Table S9. Synthetic HTS consensus perturbation stress test across 10–30% internal N-dropouts and 1–10% IUPAC ambiguities (n = 3,283 held-out evaluations).

### Supplementary Methods

#### S1. Module parameters and classification thresholds

Genogrouping and norovirus typing. Sequences shorter than 100 unambiguous nucleotide bases (strictly A/C/G/T/U; no gaps, lowercase n or IUPAC ambiguity codes) were discarded before BLASTn searches. Genogroups were assigned by BLASTn v2.17.0 [1] with -dbsize 452925. Hits shorter than 100 nt were discarded as all alignments shorter than 100 nucleotides were spurious non-calicivirus hits. Sequences were added to pre-aligned reference sets using MAFFT v7.526 (--addfragments --6merpair --keeplength). The --keeplength flag maintains the reference columns across batch queries and excludes query insertions prior to calculating distances. Tamura–Nei (TN93) neighbour-joining typing masked gaps and non-ACGT IUPAC ambiguous characters pairwise. For --max-refs-per-type 2, at most two reference viruses were retained per genotype per tree, which were the two most closely related reference viruses to the query, as measured by pairwise unambiguous overlap p-distance. All reference viruses were retained when --max-refs-per-type 0 was specified. Bootstrap support was evaluated for unrooted bipartitions grouping the query with the retained reference viruses of that genotype (Table S0, abbreviations).

*Sapovirus* uncertainty and norovirus immunotype lookup. The 95% Wilson confidence interval for pairwise nucleotide distance of the RdRp and VP1 was also included alongside the second-closest genotype or P-type and distance gap between the top two matches. A warning was reported if i) the 95% confidence interval crossed the published cut-off or ii) if a competing type was below the cut-off and as a consequence the sapovirus RdRp P-types were treated as provisional. The aa 279–540 coverage was included as relevant metadata for norovirus GII.4. The immunotypes for norovirus (A–L) and the evolutionary patterns for human norovirus GI and GII genotypes were based on Parra et al. [3].

Recombination screening. Candidate parental panels of 8 or more reference genomes were identified using blastn -evalue 1e-5, aligned using MAFFT v7.526 (--auto --thread 1) and screened using all seven methods of OpenRDP [4,5] (default parameters RDP5 and Bonferroni-corrected $p < 0.05$). Breakpoints within 250 nt were collapsed using single-linkage clustering. Support of flanking segments (segment_support()) was calculated using bootstrapped nearest-neighbour TN93 switching on each side of the breakpoint, rather than full neighbour-joining trees. This option is controlled by build_segment_trees or --no-segment-trees. Parental distinctness was normalised as min(1.0, TN93/0.10) such that a >=0.5 distinct-parents call equated to a pairwise parental TN93 divergence of >=0.05. Evidence was assigned to four tiers as described in RDP5 [5]. Calls were made as strong if ≥3 methods agreed and distinct candidate parents (normalised distinctness ≥0.5; TN93 ≥0.05), and likely if ≥3 methods agreed, but parents were close. Calls were also made as possible if two methods agreed, or one method, with a flanking TN93 bootstrap switch (≥0.7) agreeing on distinct parents, and weak if one method. After calibration of the module against the 13 discordant sapovirus genomes in Zhao et al. [2], the flanking-support requirement for strong calls (strong_require_phylo=False) was removed. Sequences less than 5,000 nt, or less than 500 informative sites or with more than 5% ambiguous bases were returned with insufficient_sequence. Supporting hits that returned the query as a primary parent resulted in parental_role_warning.

Novel-genotype screening. In the IQ-TREE method, the mean + 2 × SD patristic distance from Chhabra et al. [6] was used. Clusters with <3 members or with provisional NA labels were assigned the pooled outlier-trimmed Q3 + 3 × IQR bound of each region. The 2 × SD bound was found to exceed 0.161 in 37 of 50 clusters of sapovirus VP1 (median 0.262). *Sapovirus* VP1 was reported as novel based on the published bound ($0.161 < p \leq 0.503$), while sapovirus RdRp was not assessed (not_assessable) due to overlap of P-types below 0.266.

GII.4 antigenic-site annotation. The default CaliciTyper antigenic query reference was set to 540 aa of GII.4 Sydney_2012 VP1 (JX459908.1), and references shorter than 506 aa were refused. A user-provided post-2024 GII.4 reference can be accepted via --anchor and --reference under --unaligned. Published antigenic sites, coevolving residues and loop indels were then annotated (Table S6, [7,8]). During query input screening, the nearest VP1 reference (default) was required to be norovirus GII.4 with a match of ≥0.30 to short peptide motifs. Other non-GII.4 genotypes, including other GII genotypes (such as GII.17), other genogroups and sapoviruses were excluded unless the --skip-input-check flag was passed. Mean BLOSUM62 scores per site (site_radicality) and sequence_antigenic_alert (≥18 amino acid differences in VP1 and ≥2 sites among A, D, E or G mutated) were also reported as summaries of sequence changes only [8]. For flagged queries, deduplicated protruding (P)-domain dimers (aa 226–520, SEQ:SEQ) were exported when the --export-novel-pdimer flag was passed.

#### S2. Sapovirus polyprotein boundary curation

*Sapovirus* NS7 (RdRp) was defined using canonical positions of amino acids in reference MH541033 (relative to the start of the polyprotein). The NS6 protease is defined by amino acids 1053–1205 (153 residues) and terminates at the conserved E|N cleavage site. Mature NS7 (RdRp) is defined by residues 1206–1717 (512 residues) and the catalytic YGDD motif is located at residue 344 of the polymerase. The major capsid protein VP1 is defined by amino acids 1718–2277 (560 residues). Boundaries transferred from MH541033 in different human and animal genogroups were verified in the pooled polyprotein alignment of amino acids against the conserved E|N cleavage dipeptide, active-site YGDD motif and VP1 N-terminal columns, and subsequently against published maxima of within-genotype pairwise nucleotide distance. Agreement was found in 31/32 VP1 genotypes and 19/20 RdRp P-types, the only VP1 outlier being the divergent non-human GXVI VP1 cluster (0.330 vs 0.273). In the complete regions, 144 VP1 references across 50 genotypes and 33 genogroups and 82 RdRp references across 31 P-types and 14 P-groups were obtained.

#### S3. Benchmark subsets and reproducibility

Validation subsets. Full dataset library are in main-text Table 3. For sapovirus truncation (150–1,200 nt), 208/226 complete references spanning ≥1,200 nt were kept, with 18 shorter references excluded. 199 multi-reference sequences (127 VP1, 72 RdRp) and 9 single-reference sequences were retained. Single-reference viruses (6 VP1 and 5 RdRp) were scored separately as expected untypeable. Baseline calls in 5,986 GenBank sequences from February 2024 [9,10] were 4,295 noroviruses, 515 sapoviruses and 1,176 other *Caliciviridae* or unassigned [11,12]. Of these, 510 were assigned to sapovirus genogroups by CaliciTyper. Five divergent animal or bat sapoviruses (MT138019.1 and MT138022.1–MT138025.1, 5.6–7.9 kb) yielded nucleotide BLASTn alignments of 55–87 nt, below the 100 nt genogrouping threshold. These five records are the exact difference between the RIVM-based (515) and CaliciTyper-based (510) tables (Table S3). All 328 overlapping reference viruses were excluded, leaving 5,658 non-reference templates.

Reproducibility and resource requirements. The software was reproducibly installed via (i) bounded specifications (pyproject.toml, environment.yml), (ii) a test-verified linux-64 lockfile (environment.lock.yml, Python 3.12.16) and (iii) an Apptainer container (calicityper.sif, SHA-256 f09848454f9a343e994358910b069af2f4f36c72cf602d9b05af1bb894e326ac). The container separated the numpy<2 runtime of OpenRDP from the numpy>=2 runtime of CaliciTyper. Standard typing needs ≥2 CPU cores, ≥1 GB of RAM and ~150 MB of disk space, with a peak memory usage of 426 MB while typing 5,986 sequences with 16 threads. Recombination screening (recomb) needs ~20–50 minutes of CPU per 9-genome alignment. Identical SHA-256 digests for output TSVs under fixed seeds (seed = 1 for NJ/IQ-TREE, seed = 3 for OpenRDP) were checked for --threads 1 versus --threads 8, as well as independently rebuilt Linux systems for Python 3.12 and 3.15, with --fast-boot disabled by default.

Extending the reference dataset locally. Users can add private or newly published reference sequences without modifying official v0.8.1 by copying the reference directory locally. Vetted reference sequences are added to the alignment and re-aligned with MAFFT. If the alignment contains whole genomes, makeblastdb is used to rebuild the BLASTn database. The file manifest is updated using calicityper setup --rebuild-manifest --data-dir <dir> --custom-version 0.8.1+local, and CaliciTyper is run with CALICITYPER_DATA=<dir>. Newly appended sequences can be immediately placed in neighbour-joining trees, since --max-refs-per-type 2 orders candidate references per genotype by pairwise p-distance to each query, while --max-refs-per-type 0 keeps all references. The custom run is stored with "custom_bundle": true as well as a unique manifest SHA-256 in <out>.provenance.json. Custom references should be removed from local validation sequences to avoid data leakage.

Repositories and archived deposits. Source code, Conda specifications (environment.yml, environment.lock.yml) and Apptainer definitions (containers/calicityper-tools.def, containers/calicityper.def) are hosted at https://github.com/ahfitzpa/CaliciTyper (release v0.8.2: https://github.com/ahfitzpa/CaliciTyper/releases/tag/v0.8.2; archived software release: doi:10.5281/zenodo.25294018; concept doi:10.5281/zenodo.25007210; v0.8.2 is a packaging and documentation sync over the benchmarked v0.8.1 codebase with unchanged algorithms). The curated reference dataset (v0.8.1; manifest SHA-256 e5e7f55b803832332177a9e8d90f64606c614c2bd319d368f70efee4ec2d1475) and nine synthetic recombination alignments are archived at doi:10.5281/zenodo.24354774 (concept doi:10.5281/zenodo.24161235). Benchmarking scripts, SLURM batch jobs and figure-generation code are hosted at https://github.com/ahfitzpa/CaliciTyper_manuscript, with scored benchmark outputs and per-accession comparison tables (benchmarking-datasets-0.8.1.tar.gz) archived at doi:10.5281/zenodo.25292515 (concept doi:10.5281/zenodo.25292514). Simulated Region C capsid amplicons are archived at doi:10.5281/zenodo.7271067, and raw RIVM Norovirus Typing Tool comparator exports (results_rivm.csv) can be obtained from https://github.com/zhuzhanji/NorovirusGenotyping (commit b02c2b4).

### Supplementary Results

All supplementary figures combine colour with distinct shading patterns (diagonal stripes, cross-stripes or dots) or marker shapes so plots remain readable in greyscale and for readers with colour-vision deficiency.

#### S1. CaliciTyper matches RIVM NoroNet typing outside newly proposed taxa

The concordance between CaliciTyper and the RIVM NoroNet typing tool was 97.6% and 98.4% for genogroup and norovirus-specific results, respectively (Fig. S1(a)–(c)). For VP1 capsid, concordance was 99.5% (4,023/4,042; 19 differences) and for RdRp P-type, 99.8% (3,780/3,787; 7 differences). Micro-F1 scores of 98.9% (VP1) and 98.8% (RdRp) were achieved and macro-F1 was 94.7% for all 39 VP1 types (96.1% for $n \geq 5$) and 99.0% for all 61 RdRp types (99.1% for $n \geq 5$). Concordance of GII.4 variants was 96.2%, with a micro-F1 score of 93.7%. The lower GII.4 micro-F1 score was due to 90 variants called only by CaliciTyper and 6 variants called only by RIVM NoroNet. Each category of discrepancy was adjudicated according to current nomenclature in Table S3 (CaliciTyper_Supplementary_Tables.xlsx) [2,6].

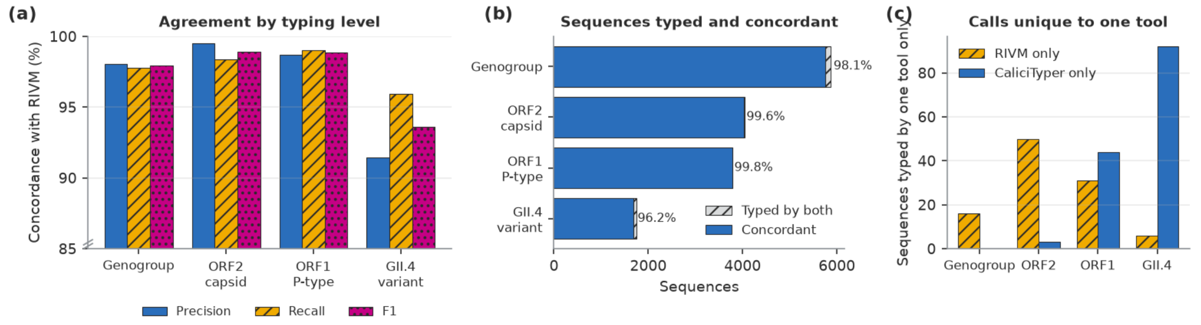



**Fig.** S1. Agreement between CaliciTyper and the RIVM NoroNet typing tool across 5,986 GenBank *Caliciviridae* sequences. (a) Precision (solid blue), recall (diagonally striped amber) and F1 score (cross-striped magenta) by typing level (y-axis broken at 85%). (b) Total sequences typed by both tools (dotted grey) alongside concordant subsets (solid blue) and percentage agreement. (c) Counts of sequences typed by RIVM NoroNet only (diagonally striped amber) or CaliciTyper only (solid blue). This demonstrates high concordance outside newly reclassified taxa.

Alt-text: Three-panel bar chart comparing CaliciTyper with RIVM NoroNet on 5,986 GenBank records: precision, recall and F1 above 91%; 96.2–99.8% agreement on shared calls; single-tool calls peaking at 90 GII.4 variants.

100% agreement was observed for all norovirus RdRp and VP1 types with ≥5 RIVM NoroNet calls outside GIX.1, GII.4, GII.P4 and GII.P6/GII.P7 (Fig. S2(a)). Concordance was 0/10 for GIX.1 and 99.6% and 99.9% for GII.4 and GII.P4, respectively. 510 of the 515 sapoviruses labelled by RIVM NoroNet were assigned to a sapovirus genogroup by CaliciTyper. Of the 515 records, 294 had a RIVM NoroNet VP1 genotype label and 285 had a named VP1 genotype assigned by both tools. 265 of these 285 records agreed, with 100% agreement outside legacy GII.7, GII.5 and GII.2 (Fig. S2(b)). Of the 213 non-reference records, 198 of the 207 dual calls agreed (95.7%, 95% CI 91.9–97.7%).

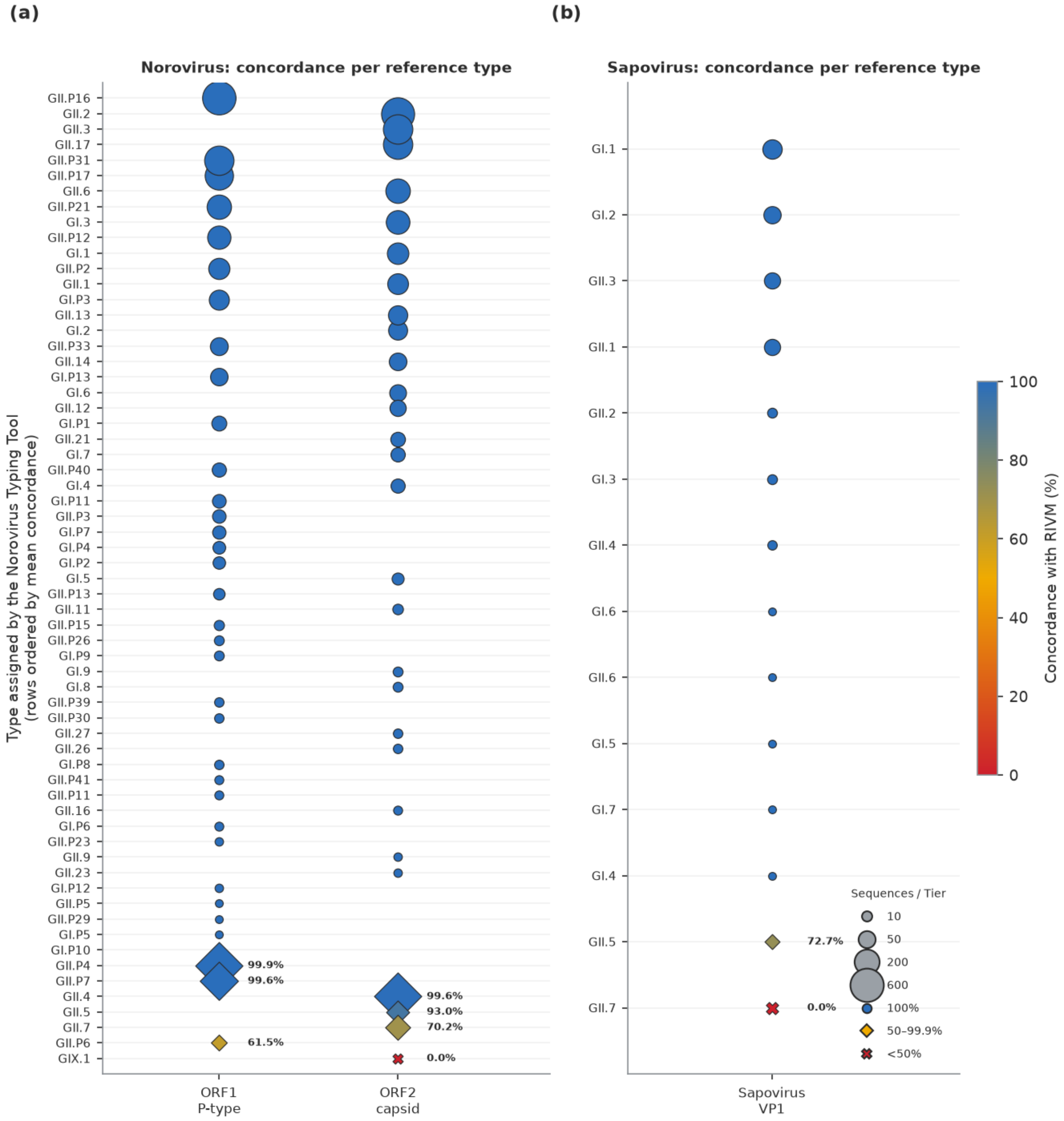



**Fig.** S2. Per-genotype agreement between CaliciTyper and the RIVM NoroNet typing tool across norovirus RdRp/VP1 types and sapovirus VP1 genotypes. Per-type concordance across 5,986 GenBank records for (a) norovirus RdRp P-types and VP1 genotypes ($n \geq 5$) and (b) sapovirus VP1 genotypes. Marker colour and shape indicate agreement tier (100% = blue circle; 90–99.9% = amber diamond; <90% = red cross), and marker area scales with sequence count. All major discrepancies reflect documented taxonomic reclassifications.

Alt-text: Two-panel dot plot of per-type concordance with RIVM NoroNet showing 100% agreement except reclassified GIX.1, GII.7, GII.5 and GII.2 clades and minor differences in GII.4, GII.P4 and GII.P7.

#### S2. Bootstrap gating prevents misassignment during norovirus leave-one-out testing

For the human norovirus GI and GII LOO analysis, all 270 testable multi-reference sequences had zero misassignments. With query-distance-ranked --max-refs-per-type 2, 268/270 (99.3%, 95% CI 97.3–99.8%) references were recovered, with 2 divergent GII.P4 references withheld below 70% bootstrap. For GI RdRp, GII RdRp, GI VP1 and GII VP1, 36/36, 107/109, 34/34 and 91/91 were recovered, respectively. Fig. S3(a)–(c) shows the previous v0.8.1 file-order selection. In total 267/270 (98.9%) references were recovered, while three GII.P4 references (X76716.1, AF145896.1 and GQ845368.2) were withheld with 45–59% support over 700–1,650 aligned sites. Sensitivity and specificity varied across temporal novelty splits over 123 dated references with the density of historical references. In 2008 VP1 provided 1.000 sensitivity and 0.591 specificity over 48 records, and RdRp provided 0.763 sensitivity and 0.632 specificity over 57 records. RdRp sensitivity and specificity were 0.857 and 0.929 respectively in 42 records in 2010, whereas VP1 was 0.727 and 0.944 respectively in 40 records. In 2012 RdRp sensitivity and specificity reached 0.900 in 30 records whereas VP1 was reduced to 0.500 sensitivity and 0.857 specificity in 26 records, suggesting that novelty thresholds might be less stable when historical data are sparsely sampled.

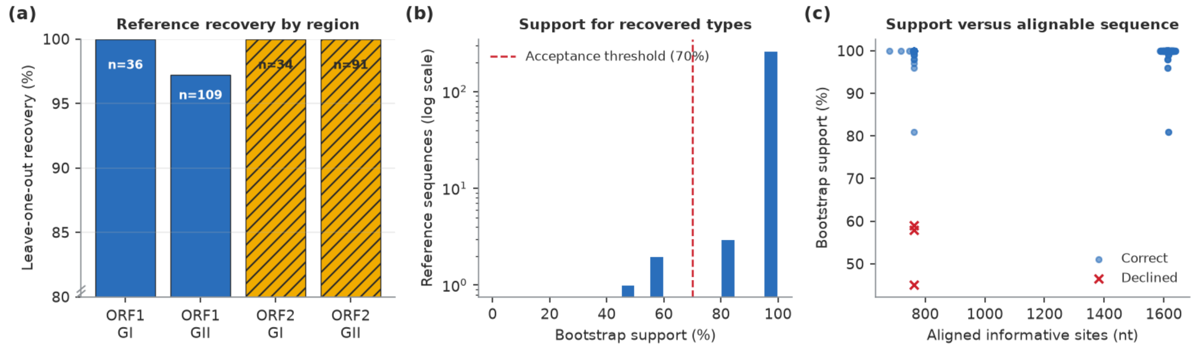


**Fig.** S3. Leave-one-out recovery and bootstrap support distributions for 270 human norovirus GI and GII reference viruses. Evaluated with seed = 1 and 100 bootstrap replicates. (a) Recovery accuracy by region and genogroup (y-axis broken at 80%). (b) Distribution of bootstrap support values (log scale) relative to the 70% acceptance threshold. (c) Bootstrap support plotted against aligned overlap columns, separating 267 recovered references (blue circles) from three withheld GII.P4 references (red crosses) in the v0.8.1 baseline run (268/270 recovered with query-distance-ranked reference selection). The 70% bootstrap threshold separated all recovered references from withheld calls without misassignment.

Alt-text: Three-panel norovirus leave-one-out chart showing 97.2–100% recovery and clean bootstrap separation of recovered sequences above 70% from withheld GII.P4 sequences.

#### S3. Sapovirus VP1 typing remains accurate on short fragments while RdRp distances overlap

The pairwise nucleotide p-distances across all four reference alignments resulted in the resolution of three peaks (Fig. S4(a)–(d)). Twenty-two of 22 multi-reference sapovirus VP1 genotypes cleared 0.161, while only 1 of 20 RdRp P-types cleared 0.266, with a minimum heterospecific RdRp distance of 0.094.

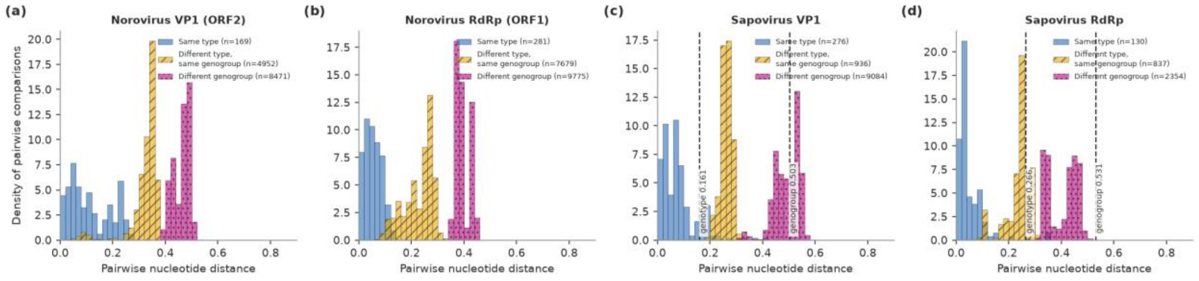


**Fig.** S4. Pairwise nucleotide distance distributions comparing intra-type, inter-type and inter-genogroup divergence in norovirus and sapovirus VP1 and RdRp. Density histograms across complete-region reference alignments for (a) norovirus VP1, (b) norovirus RdRp, (c) sapovirus VP1 and (d) sapovirus RdRp (intra-type = solid blue; intra-genogroup/inter-type = diagonally striped amber; inter-genogroup = cross-striped magenta). Vertical dashed lines mark published Zhao et al. [2] cut-offs (0.161/0.503 for VP1; 0.266/0.531 for RdRp). *Sapovirus* VP1 shows a clear distance gap at 0.161, whereas sapovirus RdRp inter-type distances overlap below 0.266.

Alt-text: Four nucleotide p-distance histograms for norovirus and sapovirus VP1 and RdRp showing clean separation in sapovirus VP1 and inter-type overlap below 0.266 in sapovirus RdRp.

Multi-reference typing accuracy remained stable across truncated sapovirus fragments ranging from 150 nt to 1,200 nt in 208 references spanning ≥1,200 nt (Fig. S5(a)). For VP1, the mean accuracy was 83.5% (2,971/3,556) with no misassignments and full-length recovery of 106/127 (95% CI 76.0–88.9%). Accuracy for 3′ VP1 fragments declined from 90% for 150 nt fragments to 80% for 1,200 nt fragments. For RdRp, the mean accuracy was 93.9% (1,894/2,016) and full-length recovery was 68/72 (95% CI 86.6–97.8%). There were eight misassignments of RdRp that were limited to MN794218 and MH922771, for 150–400 nt fragments with 10–26% coverage. A higher minimum threshold for alignment coverage (0.30) resulted in the elimination of all eight misassignments, at the cost of recall for RdRp at 0.540 and VP1 at 0.405 (Fig. S5(b), Table S1). Published-range agreement or LOO accuracy was reduced to 78% and 92% for VP1 and RdRp, respectively, for alternative ablations of TN93 and mean-cluster-distance. Nearest-neighbour p-distance was retained.

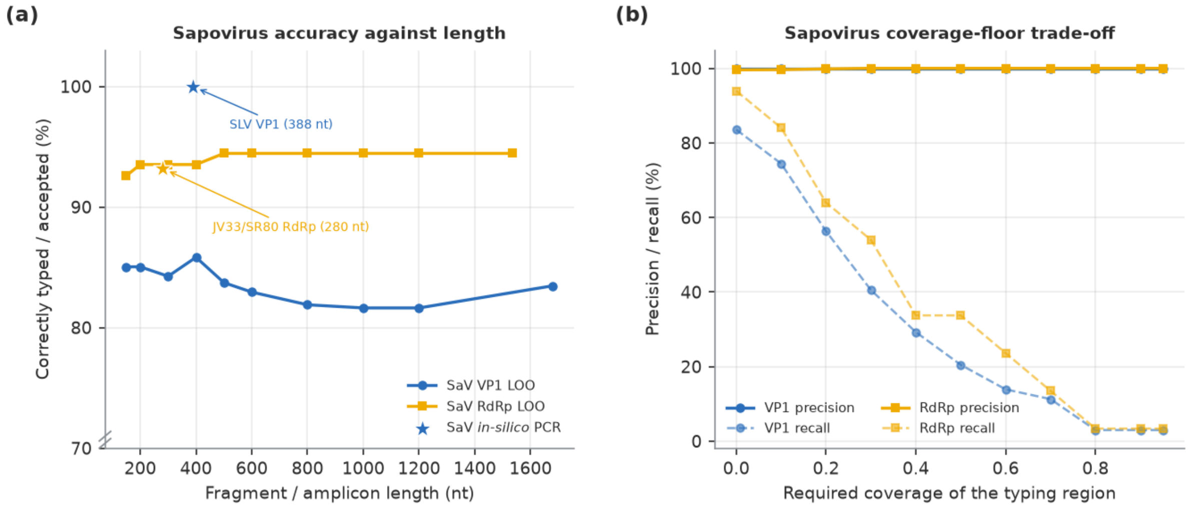


**Fig.** S5. Effect of fragment length (150–1,200 nt) and minimum alignment-coverage thresholds on sapovirus VP1 and RdRp typing accuracy, precision and recall. (a) Leave-one-out typing accuracy across 150–1,200 nt fragments and full regions for VP1 (blue circles) and RdRp (amber squares), overlaid with primer-trimmed sapovirus in-silico PCR assays (SLV VP1, 100.0%; JV33/SR80 RdRp, 93.2%; stars). (b) Accepted precision (solid lines) and recall (dashed lines) as minimum alignment-coverage thresholds increase from 0.00 to 0.95 (Table S1). *Sapovirus* VP1 typing remained accurate down to 150 nt, while raising minimum alignment coverage sharply reduced recall.

Alt-text: Two-panel sapovirus truncation plot showing stable accuracy from 150 to 1,200 nt with 100% VP1 precision and steep recall decline as minimum alignment-coverage thresholds increase.

Recomputed maximum within-type p-distances were consistent with Supplementary Table 1 of Zhao et al. [2] for 31/32 VP1 genotypes and 19/20 RdRp P-types (Fig. S6(a), (b)). The two outliers were GXVI in VP1 (0.330 vs 0.273) and GI.P1 in RdRp (0.144 vs 0–0.085 after reassignment of AJ606693). All 20 legacy RIVM NoroNet sapovirus reassignments resulted in 17 GII.7 and 3 GII.5 records being mapped to updated taxa (Fig. S6(c)). Furthermore, 9/10 panel sequences corresponded to published Table 3 dual types [2], whereas JN420370 returned no dual call.

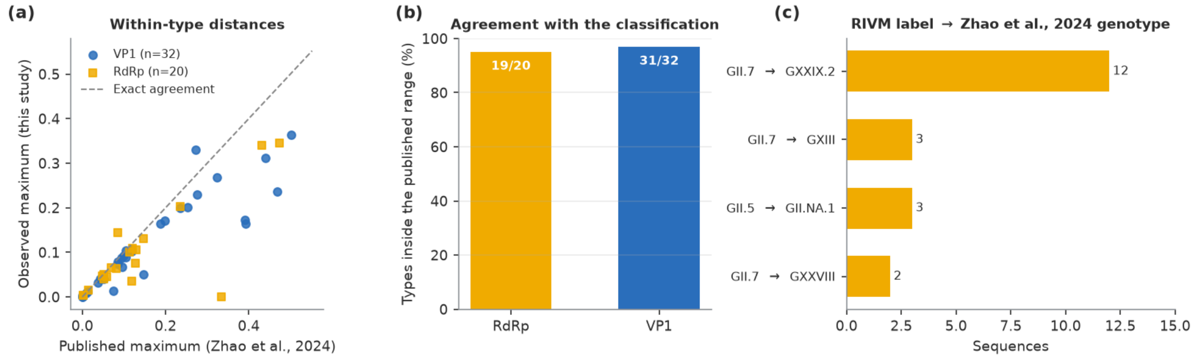



**Fig.** S6. Comparison of curated sapovirus intra-type nucleotide distances with published Zhao et al. [2] limits and reclassification of legacy RIVM NoroNet VP1 labels. (a) Recomputed versus published maximum intra-type p-distance across computable types (dashed diagonal = exact agreement). (b) Percentage of computable RdRp (19/20) and VP1 (31/32) types within published maxima. (c) Counts of all 20 legacy RIVM NoroNet GII.7 and GII.5 reassignments among 285 sapoviruses typed by both tools. Curated sapovirus references matched published within-type maxima outside two documented outliers.

Alt-text: Three-panel sapovirus reference audit showing 95.0% RdRp and 96.9% VP1 agreement with published distance maxima and the redistribution of all 20 legacy GII.7 and GII.5 calls.

#### S4. Recombination screening recovers epidemic chimeras at 87.5% sensitivity

calicityper recomb passed all nine synthetic controls (three planted norovirus recombinants, three planted sapovirus recombinants, two negative controls, one 150 nt transfer and one near-identical donor alignment) as well as a tenth genus-coordinate test [4,5]. On a small independent set of 20 controls (--seed 3, Table S5), three partial records below 5,000 nt returned insufficient_sequence. On the 17 full-length controls, likely or stronger calls were 87.5% sensitive (7/8, 95% CI 52.9–97.8%) and 77.8% specific (7/9, 95% CI 45.3–93.7%). These calls gave a PPV of 77.8% and an FPR of 22.2%, and were identical to the strong calls. All six simulations without recombination stopped at possible and norovirus GI.1[P1] Norwalk stopped at weak, while the ancestral prototypes norovirus GII.4[P4] Lordsdale (X86557.1) and sapovirus GI.1[P1] Manchester (X86560.1) were both called strong. When the threshold was changed to possible or stronger calls, specificity dropped to 11.1% (1/9).

#### S5. CaliciTyper genotypes routine surveillance amplicons while RT-qPCR assays cross-detect GIX and GIV

Genotyping PCR sweep. The 45 published non-qPCR genotyping assays (Table S2A) were extracted in-silico from the 5,658 non-reference templates with insilico_pcr_panel.py. The primer sequences were matched by IUPAC ambiguity and deoxyinosine codes, with a maximum of three mismatches allowed per primer and a required 2-nt exact match at the 3′ end. Valid amplicons were required to be between 65% and 135% (plus 60 bp) of the expected product size and have a minimum of 10 nt between the primer pairs. Both primer-inclusive and primer-trimmed amplicons were typed for --min-sites 170, 200, 250, 300, and 44/45 assays amplified (Table S2B, Fig. S7(b)). Primer–template indels, annealing kinetics, sequencing errors and mixed infections were not modelled. Of 20 reference variants of norovirus GII.4, 95 of 135 (70.4%) variant-diagnostic sites were located in amino acids 279–540 and 4 of 135 sites (3.0%) in Region C.

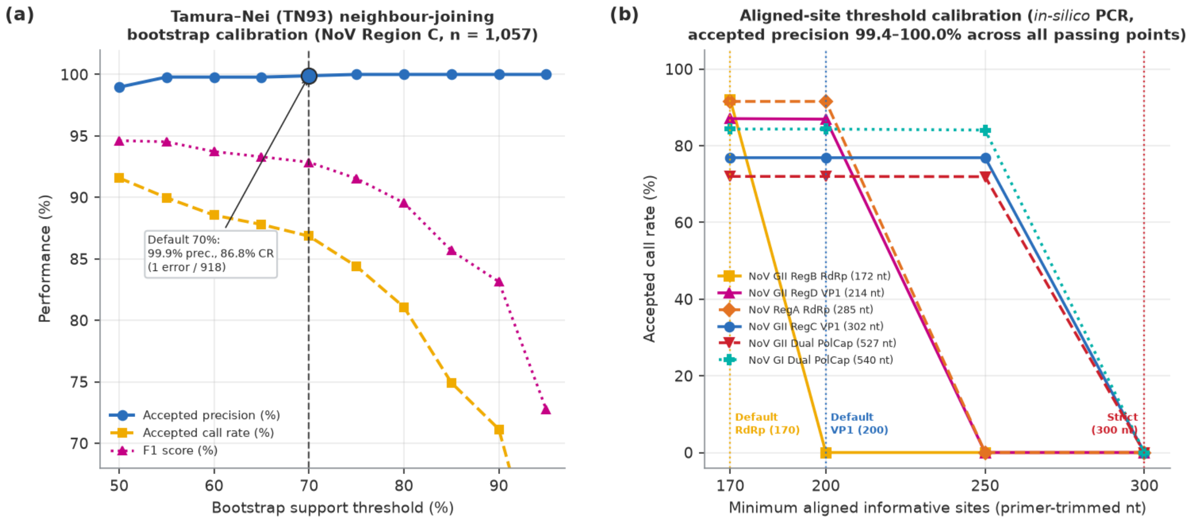


**Fig.** S7. Effect of bootstrap support (50–95%) and minimum alignment length (170–300 nt) on typing precision, call rate and F1 score across short norovirus genotyping amplicons. (a) Bootstrap threshold sweep on 1,057 simulated norovirus Region C amplicons (330–344 nt), showing accepted precision (solid blue), accepted call rate (dashed amber) and F1 score (dotted magenta). (b) Minimum alignment-length sweep across six routine primer-trimmed norovirus genotyping assays extracted from 5,658 non-reference GenBank templates (accepted precision 99.4–100.0% across passing points). These sweeps support default thresholds of 70% bootstrap and 170 nt (RdRp) or 200 nt (VP1) minimum alignment length.

Alt-text: Two-panel calibration figure showing 99.9% precision at 70% bootstrap on simulated Region C amplicons and complete assay drop-out at 300 nt versus recovery at 170 nt RdRp and 200 nt VP1.

Nextclade CLI comparison (n = 1,057 Region C amplicons). Zero norovirus or sapovirus datasets were found from the published v3 catalogue by Nextclade CLI v3.30.0, thus the experimental nextstrain/norovirus/VP1 dataset (nextclade_data/VP1, Table S7) was used. Nextclade called 1,052/1,057 amplicons (99.5%) in 2.02 s with 99.0% precision, with 10 errors all labelled qc.overallStatus = good. CaliciTyper called 918/1,057 (86.8%) amplicons with 99.9% precision and 1 error.

In-silico RT-qPCR specificity. Five standard norovirus GI and GII RT-qPCR assays targeting the ORF1/ORF2 junction were evaluated with check_rtqpcr_specificity.py across all ≥2 kb templates in the 5,986-sequence GenBank panel (Fig. S8, Table S8): ISO 15216 GI and GII, Kageyama GI and GII and Jothikumar GII (86–98 nt amplicons), requiring ≤3 mismatches per primer with an exact 2-nt 3′ clamp and ≤2 probe mismatches. All GII GenBank records (including porcine GII.11/18/19) were kept in the GII bucket. All 5 assays were genus-specific with zero hits across 510 sapovirus templates; however, differences were evident in sensitivity and genogroup cross-reactivity. Of the GI assays, ISO 15216 GI detected 84.1% of GI templates with no off-target hits. Kageyama GI detected 90.9% of GI templates, with a single off-target hit in the animal norovirus bucket (GIII/V–VII/X, 1/178, 0.6%). Of the GII assays, ISO 15216 GII detected 92.1% of GII templates and Kageyama GII 91.9%, and both GII assays detected 100.0% of GIX.1 genomes. This cross-reactivity was due to the conserved GII.P15 polymerase and GII-like ORF1/ORF2 junction in GIX.1 (formerly GII.15). In addition, ISO 15216 GII cross-detected 62.5% of GIV genomes. No off-target reactivity was detected for Jothikumar GII, which detected 63.5% of all

GenBank GII templates. Only 15 of 3,747 GII records (0.40%) were porcine GII.11/18/19, so human-only GII sensitivity was unaffected (≤63.7%). Counting mismatches in the simple way does not account for hydrolysis or minor-groove-binder (MGB) probe melting temperature or mismatch position effects. Thus, these results represent sequence-level binding limits rather than wet-lab amplification probabilities.

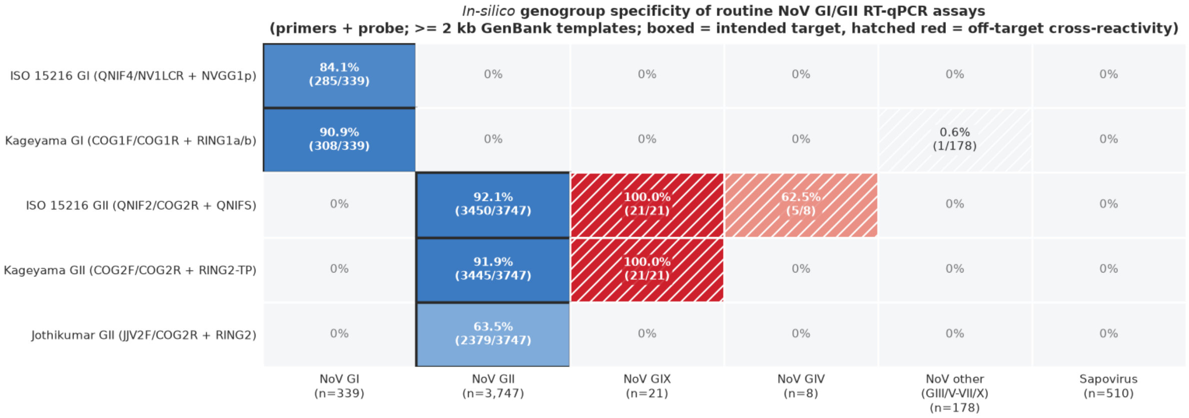


**Fig.** S8. In-silico primer-plus-probe genogroup specificity of five routine norovirus GI and GII RT-qPCR assays across ≥2 kb GenBank *Caliciviridae** templates. Cells show detection percentages and exact counts across major norovirus genogroups and sapovirus (≤3 mismatches per primer with an exact 2-nt 3′ clamp; ≤2 probe mismatches; Table S8**). Boxed blue cells mark intended genogroup targets and hatched red cells mark off-target cross-detection. All five assays excluded sapovirus (0/510), while routine GII assays cross-detected GIX.1 and GIV genomes.

Alt-text: Single-panel primer-plus-probe specificity matrix across five routine norovirus GI and GII RT-qPCR assays showing intended target detection in boxed blue, off-target GIX and GIV cross-detection by GII assays in hatched red and zero sapovirus hits.

#### S6. Antigenic execution and genus-restricted immunotype checks pass without error

The 539–540 aa coding sequences of twelve clinical norovirus GII.4 ORF2 were extracted from the GenBank panel with extract_gii4_orf2.py and processed end-to-end with calicityper antigenic --unaligned --export-novel-pdimer. All twelve were above the 0.30 GII.4 threshold, and three raised sequence_antigenic_alert. The two SEQ:SEQ P-domain dimers were deduplicated from the anchor-resolved P-domain constructs. Sequence translation and dimer export were verified.

When analysing the 20 human norovirus GI and GII genotypes spanning 10 immunotypes (B–J, L) [3], consistent immunotype and evolutionary-pattern annotations were returned. Of eight sapoviruses, six had genotype strings identical to norovirus (including sapovirus GII.4), but none received a norovirus immunotype label.

#### S7. Prospective testing on 2024–2026 genomes confirms genotype accuracy

CaliciTyper was evaluated prospectively on a preliminary independent panel of 19 publicly available 2024–2026 GenBank records (validate_post2024_lineages.py, Table S4) not included in the reference dataset or the February 2024 panel. Dual typing (type) was applied to all records and antigenic --unaligned to the eight GII.4 ORF2 sequences. All eight norovirus GII.4 sequences passed the GII.4-

restricted 0.30 peptide-motif input guard (0.736–0.894), whereas all three 2025 GII.17[P17] genomes and all eight sapoviruses (11/11 non-GII.4 records) were refused cleanly.

#### S8. Typing precision is preserved under synthetic HTS consensus perturbations

To test for robustness against artefacts generated by consensus-assembly methods typically employed for clinical and wastewater HTS, leave-one-out evaluations were performed using stress_test_hts_consensus.py (Table S9). All 270 testable multi-reference human norovirus GI and GII RdRp ($n = 145$) and VP1 ($n = 125$) sequences and 199 sapovirus RdRp ($n = 72$) and VP1 ($n = 127$) sequences were evaluated under seven different perturbation conditions including the unperturbed condition, internal contiguous N-dropouts of 10%, 20% and 30% of sites and random IUPAC ambiguity codes (R/Y/S/W/K/M) at 1%, 5% and 10% of sites. Across all 3,283 evaluations, there were no misassignments, and 100.0% accepted precision across all genera, regions and perturbation conditions. Human norovirus VP1: 100.0% (125/125) under all perturbations. Human norovirus RdRp: 97.2% (141/145, 4 withheld under 30% N-dropout) to 100.0% (145/145). *Sapovirus* RdRp: 94.4% (68/72) under all perturbations (4 withheld). *Sapovirus* VP1: 82.7% (105/127) to 84.3% (107/127) under all perturbations, compared to 106/127 in the baseline. Frameshifts due to indels typical of unpolished Oxford Nanopore assemblies were not considered in this alignment run; --with-indels is available in stress_test_hts_consensus.py for local testing of MAFFT.
